# Blood–brain barrier glial Ca2+ signaling regulates sleep across development in *Drosophila*

**DOI:** 10.64898/2026.12.18.775345

**Authors:** Javier Cavieres-Lepe, Victoria Yim, Matthew S. Kayser

## Abstract

Sleep is particularly prominent during early life, when it contributes to nervous system development. Although neuronal mechanisms of sleep regulation undergo substantial developmental changes, the contribution of non-neuronal cells to sleep regulation during early life remains poorly understood. Accumulating evidence indicates that glial Ca2+ signaling plays a role in both adult sleep regulation and nervous system development. Here, we investigate how Ca2+ signaling in blood–brain barrier (BBB) glia regulates sleep across development in *Drosophila*. Using a targeted genetic screen, we identify subperineurial glia (SPG) as a major site of Ca2+-dependent sleep regulation during larval development. Disruption of endoplasmic reticulum (ER) Ca2+ signaling in SPG increases larval sleep without detectable changes in BBB permeability, whereas perturbations of Ca2+ signaling in perineurial glia (PG) have comparatively little effect on larval sleep. In adults, Ca2+ signaling in both SPG and PG contributes to sleep regulation, and restricting perturbations of ER Ca2+ signaling in SPG to adulthood is sufficient to increase sleep. Conversely, sleep deprivation during larval development reduces intracellular Ca2+ levels in SPG and disrupts the temporal coordination of Ca2+ fluctuations across these cells. Together, our findings reveal developmental changes in the contribution of BBB glia to sleep regulation and establish a bidirectional relationship between sleep and Ca2+ signaling in glia during early life.

## Introduction

Sleep is a prominent feature of early life across species and plays a critical role in nervous system development[1–4]. Sleep during development differs from sleep in adulthood in its amount, architecture, and underlying regulatory mechanisms[3, 5, 6]. Disruption of sleep during early life can have lasting consequences for nervous system structure and function [3, 7, 8]. While considerable effort has been directed toward understanding how neuronal mechanisms of sleep regulation change across development and how sleep itself influences neuronal development, much less is known about the relationship between sleep and non-neuronal cells during early life.

Glia play diverse roles in sleep regulation. Studies in mammals have demonstrated that astrocytic Ca2+ signaling varies with behavioral state and sleep need and that manipulation of astrocytic Ca2+ signaling influences sleep [9–11]. In adult *Drosophila*, multiple glial populations contribute to sleep regulation through diverse mechanisms, including the regulation of neurotransmitter availability, cellular metabolism, and Ca2+ signaling [12–17]. A growing body of work has also identified a reciprocal relationship between sleep and the physiology of glia comprising the blood–brain barrier (BBB). Sleep influences endocytic trafficking, lipid metabolism, and barrier permeability, while genetic manipulations that alter these processes in BBB glia can influence sleep [18–21]. Whether BBB glia contribute to sleep regulation during early life, and how sleep influences the physiology of the developing BBB, remain largely unexplored.

The *Drosophila* BBB is composed of two layers of glial cells, the subperineurial glia (SPG) and perineurial glia (PG), which follow distinct developmental trajectories. SPG establish a functional diffusion barrier during embryogenesis and subsequently increase in size and ploidy to accommodate the growth of the nervous system, while PG proliferate throughout larval development to form an additional cellular layer surrounding the CNS [22–25]. Beyond their function as a diffusion barrier, SPG play an active role in coordinating nervous system development with the physiological state of the organism. In particular, SPG exhibit coordinated Ca2+ oscillations that are sensitive to nutritional status and contribute to the regulation of insulin-like peptide secretion and neural stem cell reactivation [26].

Here, we performed a targeted genetic screen of components of the Ca2+ signaling machinery in SPG and PG of larval and adult *Drosophila*. We find that larval sleep is particularly sensitive to disruption of endoplasmic reticulum Ca2+ signaling in SPG, whereas Ca2+ signaling in both SPG and PG contributes to sleep regulation in adulthood. Using *ex vivo* and *in vivo* Ca2+ imaging, we further demonstrate that sleep deprivation reduces intracellular Ca2+ levels and disrupts the temporal coordination of Ca2+ fluctuations among larval SPG cells. Together, our findings identify the developing BBB as a site of bidirectional interactions between sleep and glial physiology and reveal developmental changes in the contribution of non-neuronal cells to sleep regulation.

## Results

### ER Ca^2+^ signaling in subperineurial glia regulates larval sleep

To investigate whether Ca2+ signaling in BBB glia contributes to the regulation of early-life sleep, we performed a targeted genetic screen in SPG of second instar (L2) *Drosophila* larvae. We targeted components of the Ca2+ signaling machinery across multiple subcellular compartments, including the plasma membrane, endoplasmic reticulum (ER), and mitochondria (Table S1). Sleep-promoting phenotypes were particularly prominent following disruption of ER Ca^2+^ signaling. Knockdown of either of the ER Ca^2+^ release channels, inositol 1,4,5-trisphosphate receptor (*Itpr*) or ryanodine receptor (*RyR*), increased sleep amount, with longer and fewer sleep bouts and no changes in waking activity (Fig. 1A–H; Table S1). The increases in sleep amount and bout duration were replicated using an independent SPG driver (Fig. S1). We also confirmed that knockdown of either channel reduced intracellular Ca^2+^ levels in SPG, as assessed by GCaMP imaging (Fig. S2). Knockdown of *Stim* or *Orai*, which mediate extracellular Ca^2+^ entry in response to depletion of ER Ca^2+^ stores, similarly increased larval sleep and sleep bout duration without altering waking activity (Table S1). Outside of the ER-associated Ca2+ signaling machinery, knockdown of the plasma membrane Ca2+ channel *Ca-alpha1D* modestly increased sleep, while knockdown of the calcineurin regulatory subunit *CanB* increased sleep but also reduced waking activity. Most other manipulations, including those targeting mitochondrial Ca2+ handling and innexin-mediated intercellular communication, did not alter larval sleep (Table S1).

**Figure 1.**
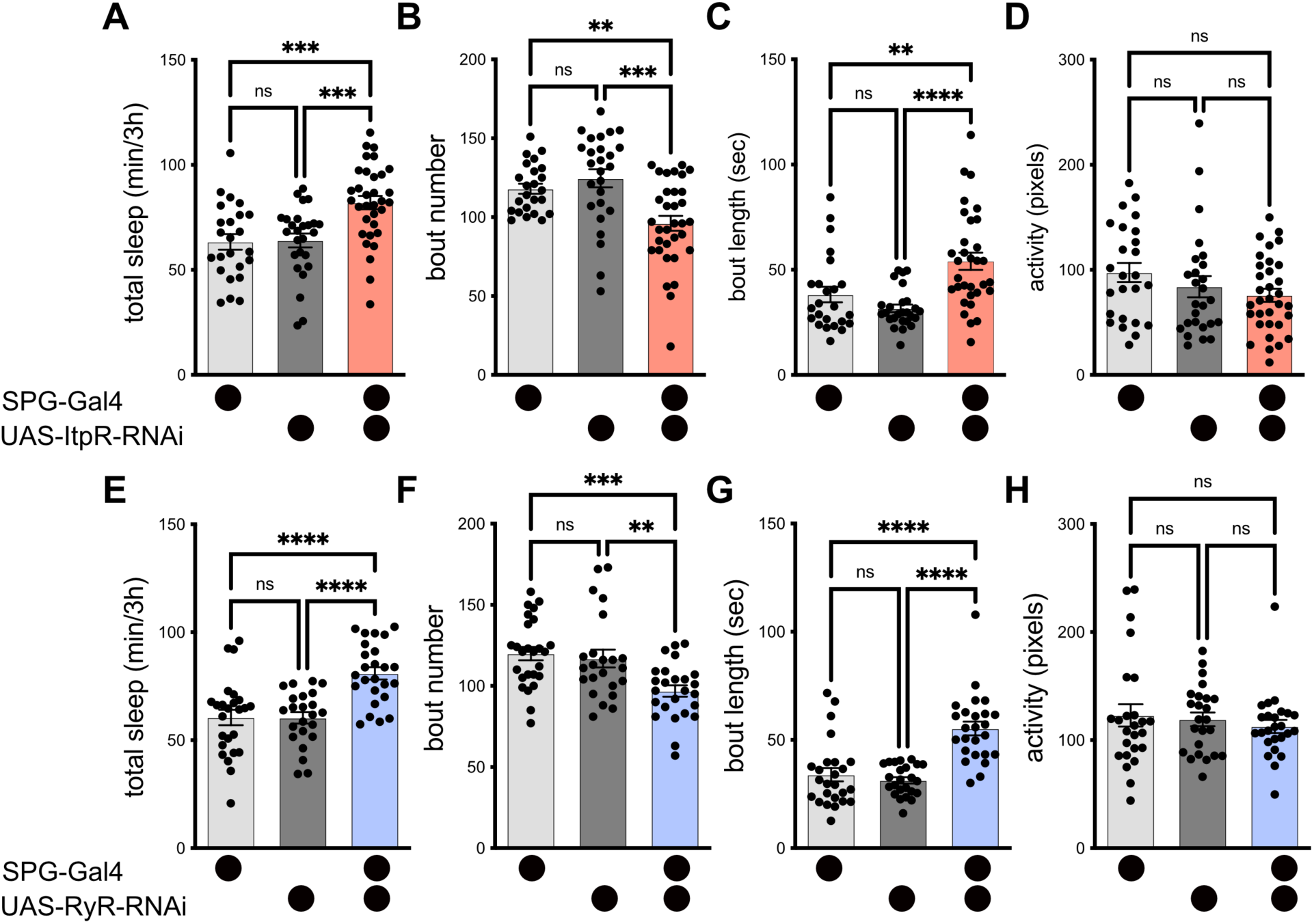
Knockdown of ER Ca^2+^ channels in SPG cells increases larval sleep. Quantification of sleep amount, bout number, bout length, and waking activity in second instar larvae expressing RNAi targeting *Itpr* (A-D) or *RyR* (E-H) under the control of the subperineurial glia driver (*moody*-Gal4), compared with their respective genetic controls. n = 25-33 larvae per genotype. Statistical comparisons were performed using one-way analysis of variance (ANOVA) followed by Tukey’s multiple-comparisons test (A–C, E, G– H) or the Kruskal–Wallis test followed by Dunn’s multiple-comparisons test (D, F), as appropriate based on normality assessment. For this and all subsequent figures, unless otherwise specified, data are presented as mean ± SEM. ns, not significant; *p < 0.05, **p < 0.01, ***p < 0.001, ****p < 0.0001.

Because reducing Ca^2+^ release from the ER increased larval sleep, we next asked whether manipulations predicted to increase cytosolic Ca^2+^ levels in SPG would decrease sleep. We knocked down the sarco/endoplasmic reticulum Ca^2+^ ATPase (*Serca*), which pumps Ca^2+^ from the cytosol into the ER, or overexpressed Gq, which promotes IP₃-mediated Ca^2+^ release from the ER [27]. Rather than decreasing sleep, both manipulations modestly increased larval sleep, with longer sleep bouts and no changes in waking activity (Fig. S3). These results point to disruption of normal ER Ca2+ dynamics, rather than a particular direction of change in cytosolic Ca2+ levels, as a potential basis for the observed sleep phenotypes.

In adult flies, increased BBB permeability has been linked to increased sleep [20]. We therefore asked whether the sleep-promoting effects of disrupting ER Ca2+ signaling in SPG were associated with changes in BBB permeability. Using a fluorescent dextran penetration assay, we found no increase in BBB permeability following knockdown of either *Itpr* or *RyR* in SPG (Fig. S4). Collectively, these results identify ER Ca2+ signaling in SPG as an important regulator of larval sleep and point to a role for SPG in sleep regulation beyond their function as a diffusion barrier.

### Ca^2+^ signaling in subperineurial glia regulates sleep across development

To determine whether the role of SPG Ca^2+^ signaling in sleep regulation is conserved across development, we extended our screen to adult flies (Table S2). As in larvae, knockdown of *Itpr* or *RyR* in SPG increased sleep in adults. Knockdown of *Itpr* increased nighttime sleep, whereas knockdown of *RyR* increased both daytime and nighttime sleep (Fig. 2). In both cases, increased sleep was primarily attributable to longer sleep bouts, with no changes in waking activity. While knockdown of *Orai* increased daytime sleep, knockdown of *Stim* resulted in reduced and fragmented sleep during both the day and night, accompanied by reduced waking activity (Table S2). Knockdown of the plasma membrane Ca2+ channels *Ca-alpha1T* or *cacophony*, or the calcineurin regulatory subunit *CanB*, also increased sleep in adults without significant changes in waking activity. Several manipulations tolerated during larval development, including knockdown of *Serca*, *MCU*, or *Letm1*, were lethal in adults. While ER Ca2+ signaling in SPG contributes to sleep regulation at both developmental stages, the effects of perturbing individual components of the Ca2+ signaling machinery differ between larvae and adults.

**Figure 2.**
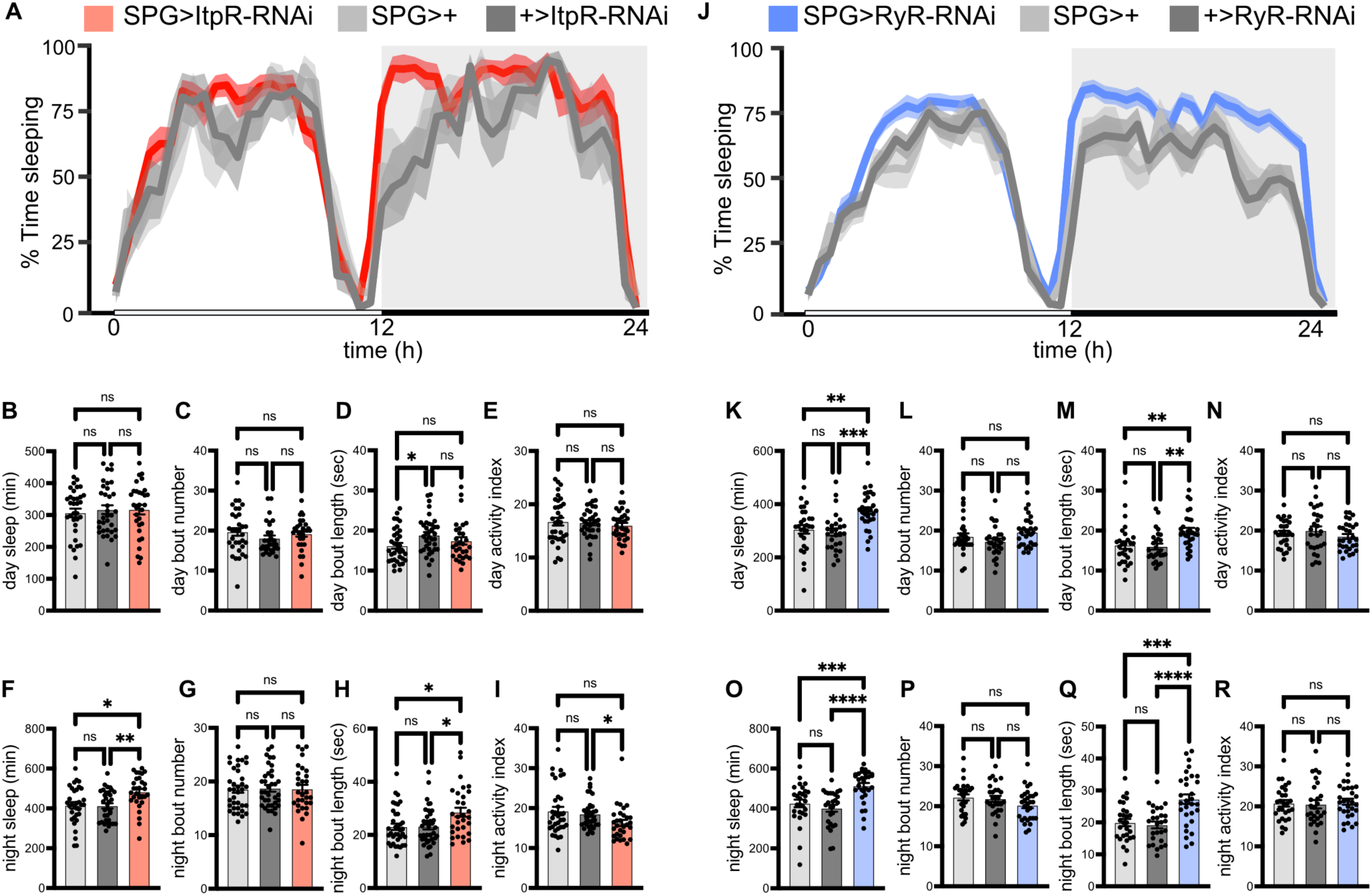
Knockdown of ER Ca^2+^ channels in SPG cells increases sleep in adult flies. Sleep parameters of adult flies expressing RNAi targeting Itpr (A-I) or RyR (J-R) in SPG cells (*moody-*GAL4 driver) and their respective genetic controls. (A, J) Sleep profiles showing sleep amount (%) in rolling 30-min bins across the day (ZT0-12, light) and night (ZT12-24, dark). Daytime sleep parameters are shown in (B-E) and (K-N), and nighttime sleep parameters in (F-I) and (O-R). Each data point represents one fly. N= 30-35 flies per genotype. Bar plots show mean ± SEM. Statistical comparisons were performed using one-way ANOVA followed by Tukey’s multiple-comparisons test or the Kruskal–Wallis test followed by Dunn’s multiple-comparisons test, as appropriate based on normality assessment. For this and all subsequent figures, unless otherwise specified, data are presented as mean ± SEM. ns, not significant; *p < 0.05, **p < 0.01, ***p < 0.001, ****p<0.0001

We next wanted to distinguish between a developmental requirement for Ca2+ signaling in SPG and an ongoing role in sleep regulation during adulthood. We used the temperature-sensitive GAL4 repressor tub-GAL80ts [28] to restrict knockdown of *Itpr* or *RyR* in SPG to the post-eclosion period (Fig. 3A). Following five days of knockdown, both manipulations increased nighttime sleep and sleep bout number relative to both genetic controls (Fig. 3G, H, P, Q). Effects on sleep bout duration and waking activity were less consistent, with differences observed between the genetic controls themselves. Thus, perturbation of ER Ca2+ signaling in SPG during adulthood is sufficient to increase sleep.

**Figure 3.**
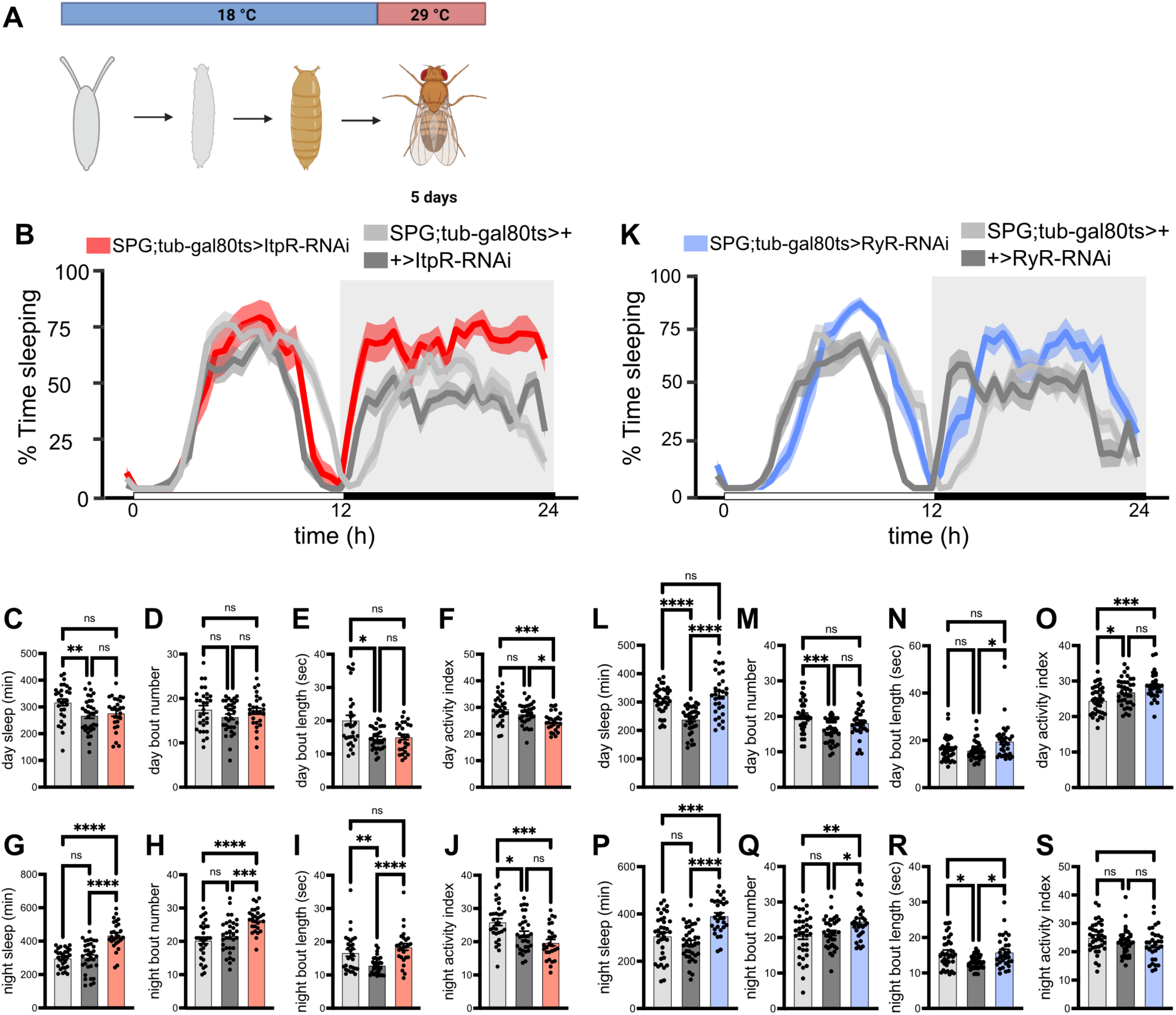
Knockdown of ER Ca^2+^ signaling promotes adult sleep beyond a restricted developmental time window. (A) Schematic illustrating the temporal restriction of *ItpR* or *RyR* knockdown in SPG cells (*moody-*GAL4) using the temperature-sensitive, ubiquitously expressed GAL4 repressor (tubGAL80ts). (B, K) Sleep profiles showing sleep amount (%) in rolling 30-min bins across the light (ZT0-12) and dark (ZT12-24). Daytime sleep parameters are shown in (C-F) and (L-O), and nighttime sleep parameters in (G-J) and (P-S). Each data point represents an individual fly. N= 26-40 flies per genotype. Bar plots show mean ± SEM. Statistical significance was assessed using ANOVA followed by Tukey’s multiple-comparisons test (F–H, L, O, P, Q) or the Kruskal–Wallis test followed by Dunn’s multiple-comparisons test (C–E, I, J, M, N, R, S). ns, not significant; *p < 0.05, **p < 0.01, ***p < 0.001, ****p < 0.0001.

### Ca2+-dependent regulation of sleep by perineurial glia emerges in adulthood

Having identified a role for Ca2+ signaling in SPG in sleep regulation across development, we next asked whether Ca2+ signaling in perineurial glia (PG), the other glial cell type comprising the BBB, also regulates sleep. To target PG, we used NP6293-GAL4, a well-characterized driver previously used to label and genetically manipulate PG during larval development [22, 29]. In contrast to SPG, knockdown of *Itpr* or *RyR* in PG did not consistently alter larval sleep amount, architecture, or waking activity (Fig. 4). Similarly, knockdown of other components of the Ca2+ signaling machinery localized to the ER, plasma membrane, or mitochondria had little effect on larval sleep amount (Table S3). While *Serca* knockdown in PG did not alter larval sleep, Gq overexpression increased sleep bout duration and waking activity, with a modest increase in sleep amount relative to one genetic control (Table S3). With the exception of Gq overexpression, perturbations of Ca2+ signaling in PG therefore had little effect on larval sleep, suggesting that Ca2+-dependent regulation of sleep by BBB glia during early life is largely restricted to SPG.

**Figure 4.**
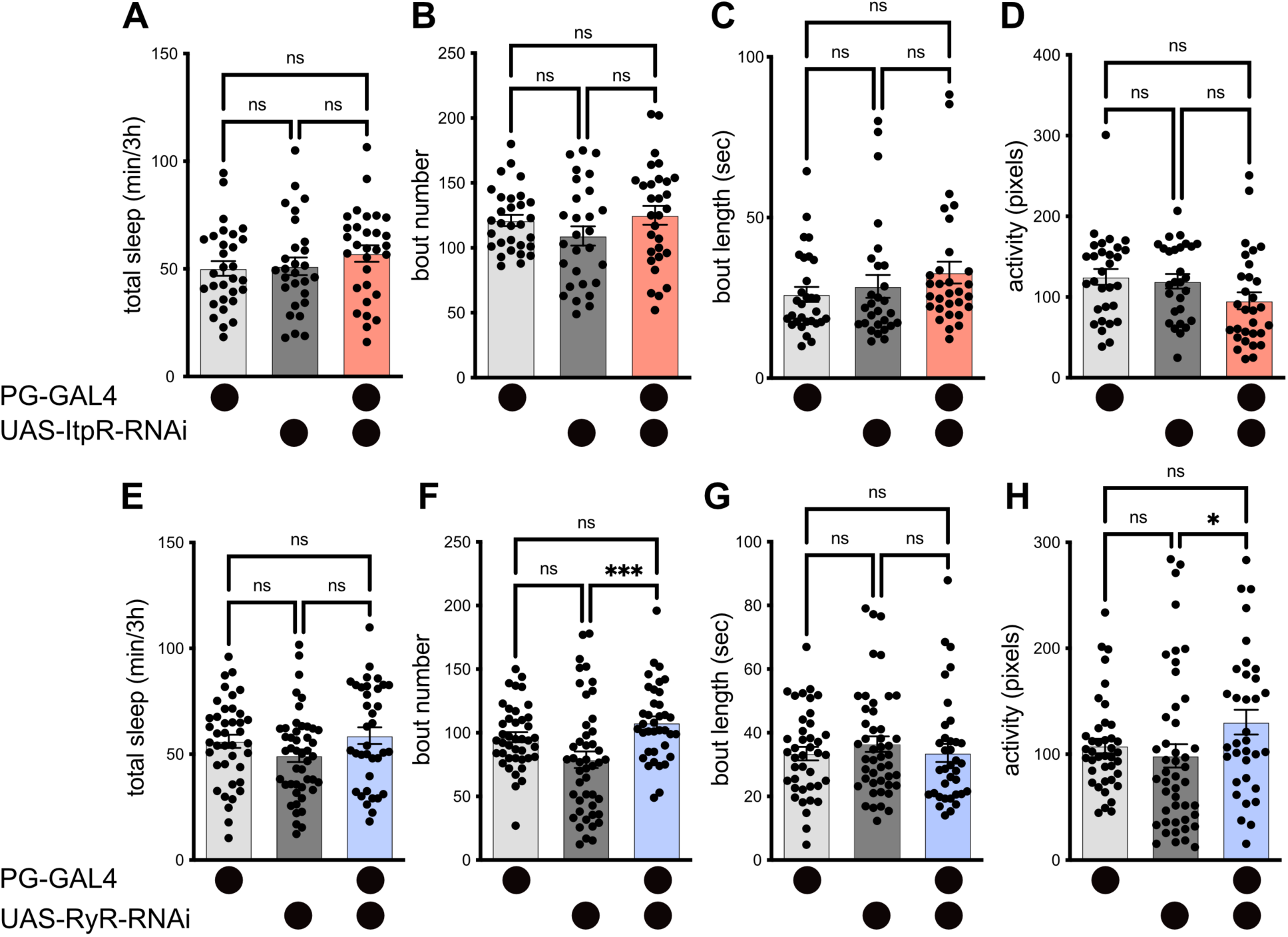
Knockdown of ER Ca^2+^ channels in PG cells does not affect larval sleep. Quantification of sleep amount, bout number, bout length, and waking activity in second instar larvae expressing RNAi targeting *Itpr* (A-D) or *RyR* (E-H) under perineurial glia driver (*NP6293*-Gal4) and their respective genetic controls. n = 32-42 larvae per genotype. Statistical comparisons were performed using ANOVA followed by Tukey’s multiple-comparisons test (A, B, E, F) or the Kruskal–Wallis test followed by Dunn’s multiple-comparisons test (C, D, G, H). ns, not significant; *p < 0.05, **p < 0.01, ***p < 0.001, ****p < 0.0001.

In contrast to our findings in larvae, disruption of Ca2+ signaling in PG altered sleep in adult flies. Knockdown of *Itpr* increased nighttime sleep, primarily through an increase in sleep bout duration, whereas knockdown of *RyR* did not consistently alter sleep (Fig. 5). Knockdown of *Stim*, but not *Orai*, also increased nighttime sleep, while knockdown of *Serca* increased both daytime and nighttime sleep (Table S4). Beyond components of ER Ca2+ signaling, knockdown of the plasma membrane Ca2+ channel *Ca-alpha1T* increased both daytime and nighttime sleep, whereas knockdown of the mitochondrial Ca2+ uniporter (*MCU*) increased nighttime sleep (Fig. 6). Other manipulations primarily affected sleep architecture: knockdown of *Ca-alpha1D* or *Micu1* promoted nighttime sleep consolidation, while disruption of innexin-mediated intercellular communication resulted in sleep fragmentation (Table S4). Changes in sleep following knockdown of *Serca*, *Stim, Ca-alpha1T*, or *Ca-alpha1D*, or disruption of innexin-mediated communication, were accompanied by changes in waking activity (Table S4). Collectively, comparison of the genetic screens across developmental stages reveals a sensitivity of larval sleep to perturbations of ER Ca2+ signaling in SPG, whereas in adulthood, Ca2+ signaling across multiple subcellular compartments in both BBB glial populations contributes to sleep regulation (Table 1).

**Figure 5.**
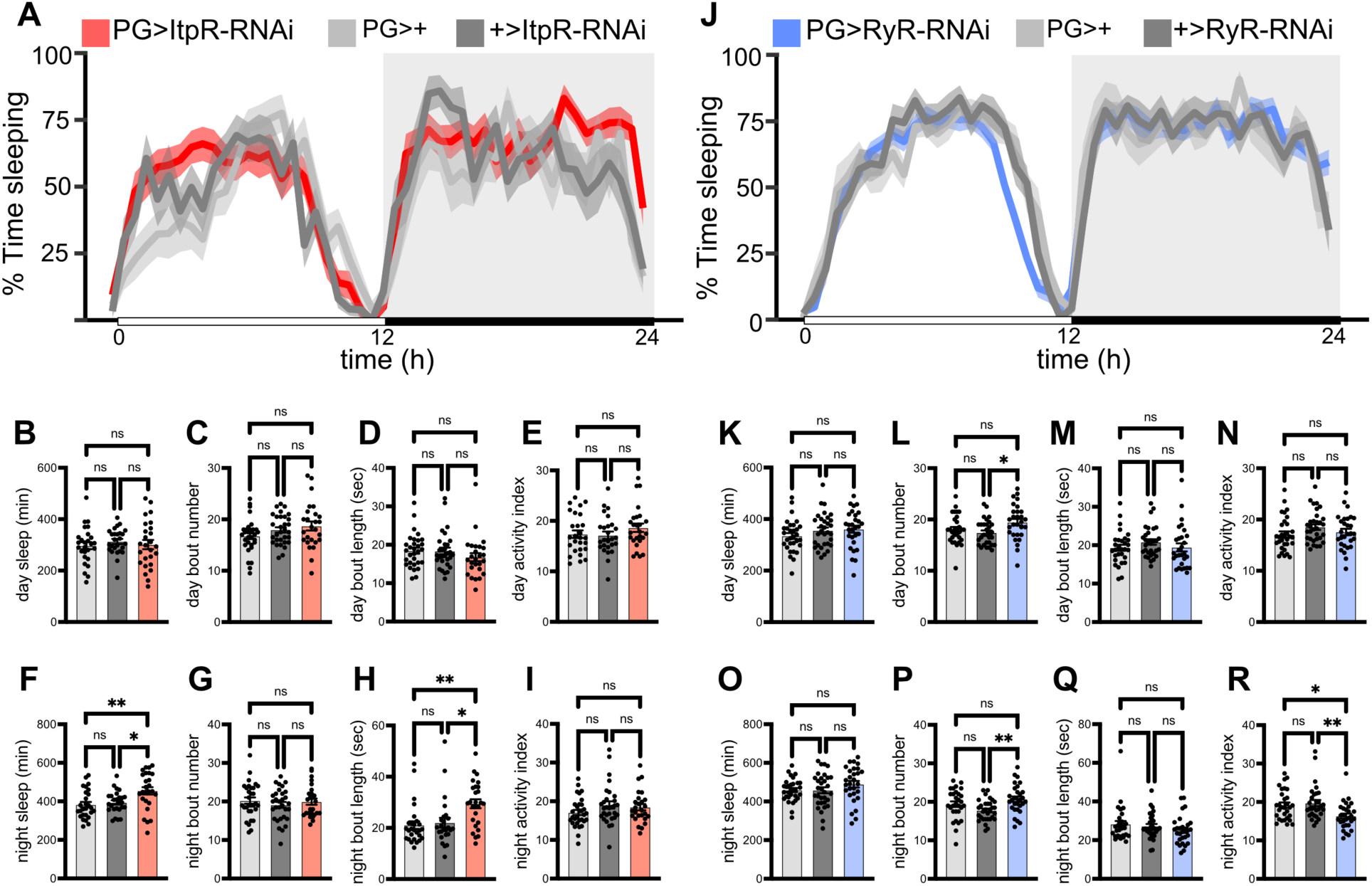
Knockdown of *ItpR*, but not *RyR*, in PG cells increases nighttime sleep in adult flies. Sleep parameters of adult flies expressing RNAi targeting *ItpR* (A-I) or *RyR* (J-R) in PG cells (*NP6293-Gal4* driver) and their respective genetics controls. (A, J) Sleep profiles showing sleep amount (%) in 30-min rolling bins across the day (ZT0-12, light) and night (ZT12-24, dark). Daytime sleep parameters are shown in (B-E) and (K-N), and nighttime sleep parameters in (F-I) and (O-R). Each data point represents one fly. N= 28-32 flies per genotype. Bar plots show mean ± SEM. Statistical significance was assessed using ANOVA followed by Tukey’s multiple-comparisons test (C, E, F, K, L, N–P) or the Kruskal–Wallis test followed by Dunn’s multiple-comparisons test (B, D, G–I, M, Q, R). ns, not significant; *p < 0.05, **p < 0.01

**Figure 6.**
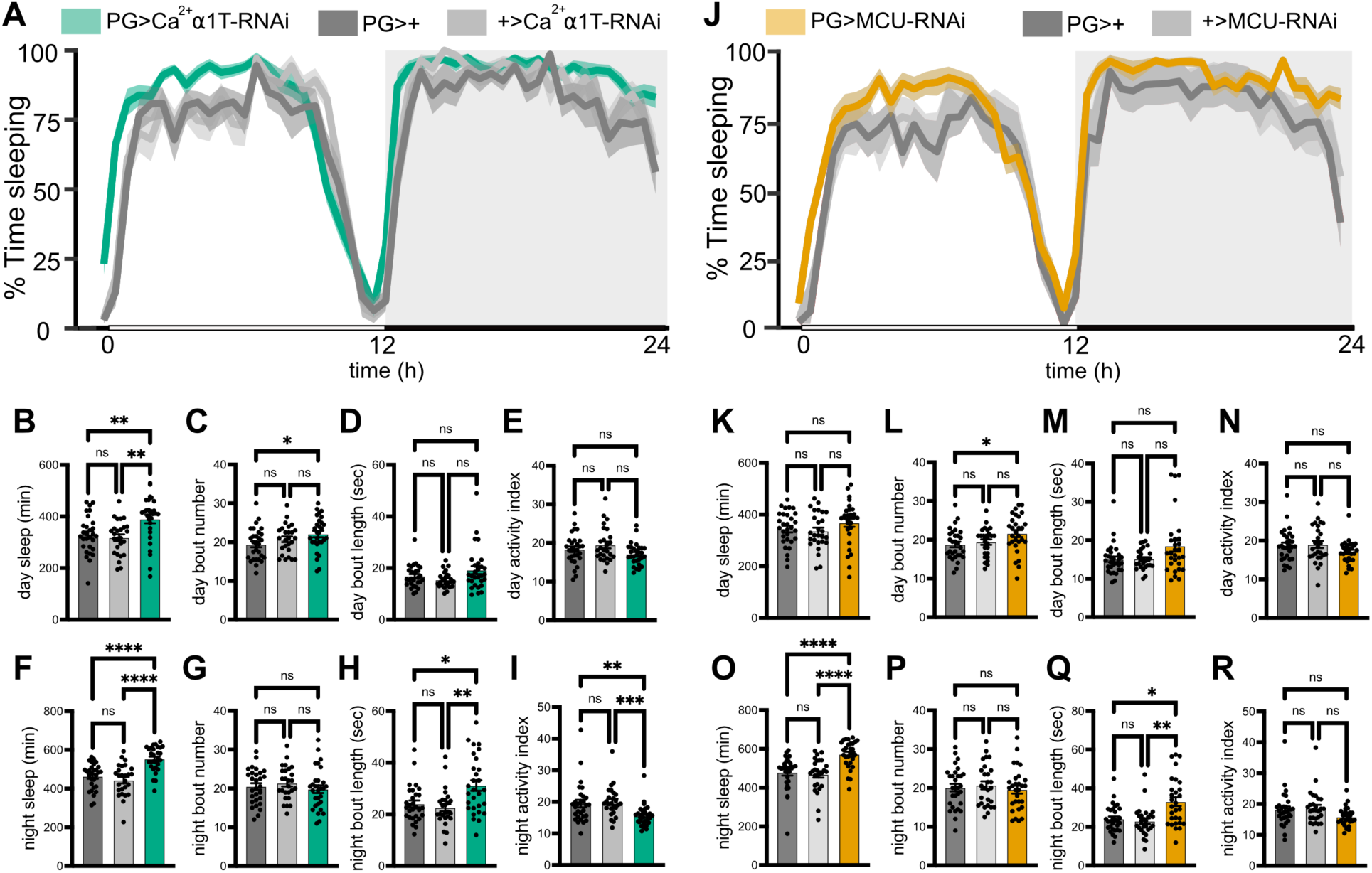
Knockdown of a plasma membrane Ca^2+^ channel or a mitochondrial Ca^2+^ importer in PG cells increases sleep in adult flies. Sleep parameters of adult flies expressing RNAi targeting the plasma membrane Ca^2+^ channel *Ca^2+^α1*T (A-I) or the mitochondrial Ca^2+^ uniporter (MCU) (J-R) in PG cells (*NP6293-Gal4* driver) and their respective genetics controls. (A, J) Sleep profiles showing sleep amount (%) in 30-min rolling bins across the day (ZT0-12, light) and night (ZT12-24, dark). Daytime sleep parameters are shown in (B-E) and (K-N), and nighttime sleep parameters in (F-I) and (O-R). Each data point represents one fly. N= 27-30 flies per genotype. Bar plots show mean ± SEM. Statistical significance was assessed using ANOVA followed by Tukey’s multiple-comparisons test (B, C, E–G, L, P) or the Kruskal–Wallis test followed by Dunn’s multiple-comparisons test (D, H, I, K, M–O, Q, R). ns, not significant; *p < 0.05, **p < 0.01, ***p < 0.001, ****p < 0.0001. Source data are provided in the Source Data file.

**Table 1.**
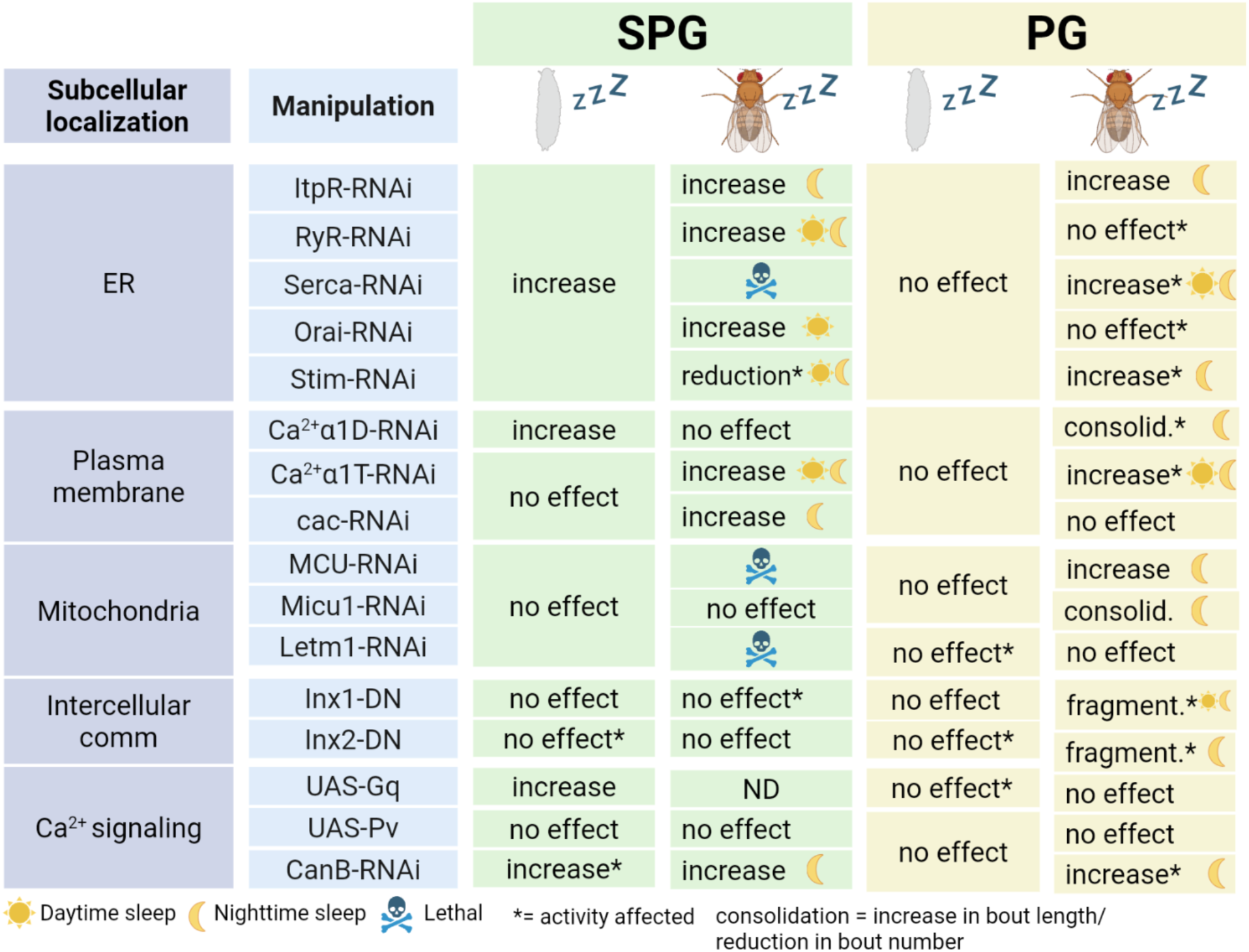
Summary of sleep phenotypes following manipulation of Ca²⁺ homeostasis and signaling in subperineurial glia (SPG) and perineurial glia (PG).

|  |  | **SPG** |  | **PG** |  |
| **Subcellular localization** | **Manipulation** | 🐛 zzZ | 🪰 zzZ | 🐛 zzZ | 🪰 zzZ |
|---|---|---|---|---|---|
| ER | ItpR-RNAi | increase | increase ☾ | no effect | increase ☾ |
|  | RyR-RNAi |  | increase ☀☾ |  | no effect* |
|  | Serca-RNAi |  | ☠ |  | increase* ☀☾ |
|  | Orai-RNAi |  | increase ☀ |  | no effect* |
|  | Stim-RNAi |  | reduction* ☀☾ |  | increase* ☾ |
| Plasma membrane | Ca<sup>2+</sup>α1D-RNAi | increase | no effect | no effect | consolid.* ☾ |
|  | Ca<sup>2+</sup>α1T-RNAi | no effect | increase ☀☾ |  | increase* ☀☾ |
|  | cac-RNAi |  | increase ☾ |  | no effect |
| Mitochondria | MCU-RNAi | no effect | ☠ | no effect | increase ☾ |
|  | Micu1-RNAi |  | no effect |  | consolid. ☾ |
|  | Letm1-RNAi |  | ☠ | no effect* | no effect |
| Intercellular comm | Inx1-DN | no effect | no effect* | no effect | fragment.* ☀☾ |
|  | Inx2-DN | no effect* | no effect | no effect* | fragment.* ☾ |
| Ca<sup>2+</sup> signaling | UAS-Gq | increase | ND | no effect* | no effect |
|  | UAS-Pv | no effect | no effect | no effect | no effect |
|  | CanB-RNAi | increase* | increase ☾ |  | increase* ☾ |

☀ Daytime sleep
☾ Nighttime sleep
☠ Lethal
\*= activity affected
consolidation = increase in bout length/reduction in bout number

### Sleep deprivation disrupts Ca2+ signaling in larval subperineurial glia

We next investigated whether sleep itself might influence Ca2+ signaling in SPG. We sleep deprived L2 larvae for 4 h using high-intensity blue light stimulation, as previously described [6], and subsequently measured intracellular Ca2+ levels in SPG *ex vivo* using GCaMP6s with tdTomato as a reference fluorophore (Fig. 7A–C). Sleep deprivation reduced the GCaMP6s/tdTomato fluorescence ratio in SPG at the surface of the brain lobes (Fig. 7D). Due to variability in Ca2+ levels among individual SPG cells [26], we also averaged fluorescence ratios across cells within each larva. The reduction in intracellular Ca2+ levels following sleep deprivation was evident at both the cellular and animal levels (Fig. 7D–E).

**Figure 7.**
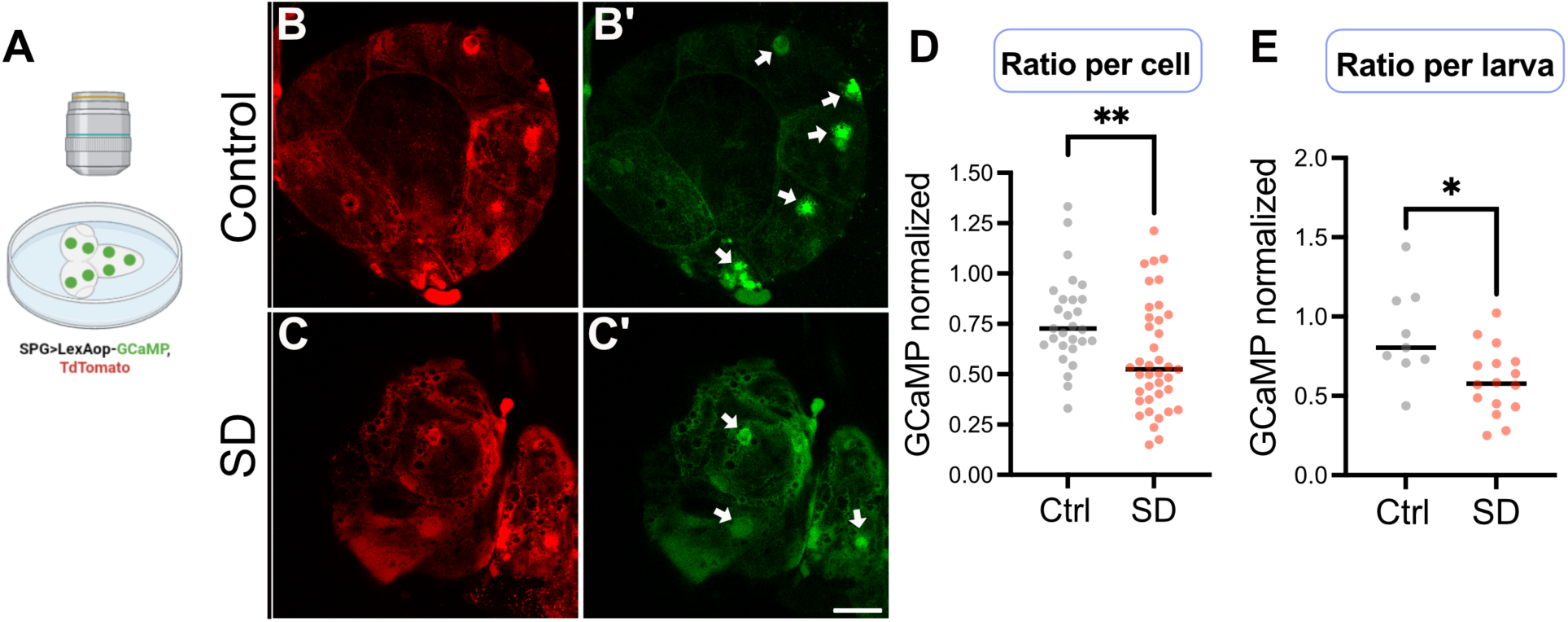
Sleep deprivation reduces intracellular Ca2+ levels in larval SPG *ex vivo*. **A.** Schematic representation of a larval brain expressing GCaMP6 and TdTomato in SPG cells (*mdr65-LexA* driver). The box indicates the brain lobe shown in panels B-C. *Ex vivo* imaging of SPG cells from second instar larvae in normally sleeping (**B-B’**) and sleep-deprived (**C-C’**) groups. Arrows indicate SPG nuclei. Scale bar: 20 µm. Quantification of the GCaMP6s/TdTomato fluorescence ratio per cell (**D**) and per larva (**E**). For (D), n=30 (control) and n=38 (SD); for (E), n= 9 (control) and n= 15 (SD). Statistical comparisons were performed using the Mann–Whitney U test (D) or Welch’s t-test (E). *p < 0.05, **p < 0.01.

SPG cells exhibit coordinated Ca2+ oscillations in the developing *Drosophila* CNS [26]. To determine how sleep loss affects these dynamics, we performed in vivo two-photon Ca2+ imaging of SPG in L2 larvae following 4 h of sleep deprivation (Fig. 8A–C; Fig. S5A–B). We recorded Ca2+ dynamics in individual SPG cells over a 10-min period and assessed the temporal coordination of Ca2+ fluctuations among cells using pairwise cross-correlation analysis. In control larvae, Ca2+ fluctuations among SPG cells were highly coordinated, with cross-correlations peaking at or near zero lag (Fig. 8D–E; Fig. S5C–D), indicating that intracellular Ca2+ levels rise and fall nearly simultaneously across cells. Following sleep deprivation, zero-lag correlation coefficients were significantly reduced among SPG cells in both the ventral nerve cord (VNC) and brain lobes (Fig. 8F; Movies S1 and S2). Thus, in addition to reducing intracellular Ca2+ levels in SPG, sleep deprivation disrupts the temporal coordination of Ca2+ signaling across these cells.

**Figure 8.**
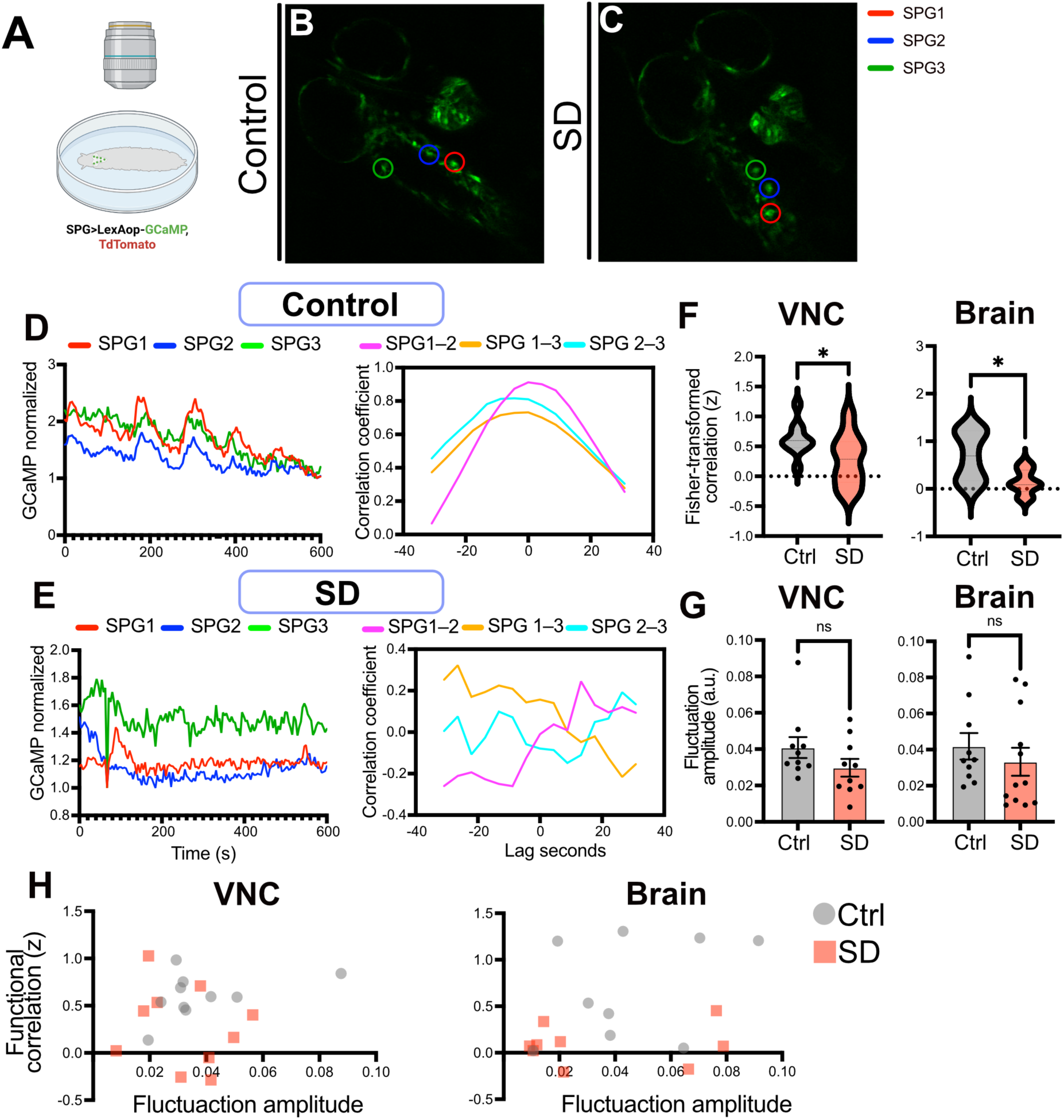
Larval SD disrupts the temporal coordination of Ca^2+^ signals among SPG cells *in vivo*. **A**. Schematic representation of live L2 expressing GCaMP6s and TdTomato in SPG cells (mdr65-LexA driver) imaged using two-photon microscopy. (**B-C**) Representative images of SPG cells in control (**B**) and sleep-deprived (**C**) larvae. Circles indicate three SPG cells in the VNC selected for analysis. Cells with clearly identifiable nuclei were selected for imaging analysis. Scale bar: 50 µm. (**D-E**) (Left) Representative time series showing normalized GCaMP6s/TdTomato fluorescence ratios from the three SPG cells indicated in (B-C), recorded over 10 min in control and SD larvae. Fluorescence ratios were normalized to the minimum value of each region of interest. (Right) Representative pairwise cross-correlation curves from the VNC recordings shown in (D,E). Cross-correlations were calculated for all three possible pairs of SPG cells across temporal shifts (lags) ranging from -7 to +7 frames (approximately −31 to +31 s). (**F**) Quantification of intercellular Ca2+ coordination among SPG cells within the VNC and brain lobes of control and sleep-deprived larvae. Pearson correlation coefficients at zero lag were Fisher z-transformed and averaged across the three ROI pairs to obtain one value per animal. Ten animals were analyzed per condition. Data are presented as violin plots. Welch’s t-test. P < 0.05, unpaired. (**G**) Fluctuation amplitude was quantified as the standard deviation of the detrended GCaMP6s/TdTomato fluorescence ratio for individual SPG cells in control and sleep-deprived (SD) larvae. Animal-level analysis of fluctuation amplitude in the VNC and brain lobes. For each larva, fluctuation amplitude values from individual ROIs were averaged within each anatomical region, with each dot representing one animal. Bars represent mean ± SEM. Mann Whitney test. *p*< 0.05; ns, not significant. (**H**) Relationship between intercellular calcium coordination and calcium fluctuation amplitude in the VNC (left) and brain lobes (right). Each dot represents one animal. For the VNC, linear regression in control (R² = 0.1898, p = 0.2082) and SD (R² = 0.0426, p = 0.5673). Amplitude-by-condition interaction was not significant (p = 0.2749), providing no evidence that the slopes differed between conditions. For the brain lobes in control (R² = 0.1335, p = 0.3335) and SD (R² = 0.0162, P = 0.7445). The amplitude-by-condition interaction was also not significant (p = 0.3775).

We next asked whether the reduced temporal coordination of Ca2+ signals following sleep deprivation could be accounted for by changes in the magnitude of Ca2+ fluctuations in individual SPG cells. We quantified fluctuation amplitude as the standard deviation of the detrended GCaMP6s/tdTomato fluorescence ratio for each cell. Because our measure of intercellular coordination reflects the temporal relationship between Ca2+ signals across multiple cells within an animal, we first averaged fluctuation amplitudes across cells within each animal. Mean fluctuation amplitude trended lower following sleep deprivation in both the VNC and brain lobes, although these differences did not reach statistical significance (Fig. 8G). Analysis of fluctuation amplitudes at the cellular level, accounting for the nesting of cells within animals, similarly revealed a non-significant trend toward smaller Ca2+ fluctuations following sleep deprivation in both regions (Fig. S6).

To determine whether animals with smaller Ca2+ fluctuations also exhibited lower levels of intercellular coordination, we performed linear regression analysis of fluctuation amplitude and intercellular coordination at the animal level. In both the VNC and brain lobes, fluctuation amplitude explained relatively little of the variability in intercellular coordination in either control or sleep-deprived larvae, with no significant relationships observed in either condition (Fig. 8H). Indeed, animals with similar Ca2+ fluctuation amplitudes exhibited a wide range of intercellular coordination, and relatively high levels of coordination were observed even in animals with small Ca2+ fluctuations. These findings suggest that the effects of sleep deprivation on Ca2+ dynamics extend beyond changes in signaling within individual SPG cells to disrupt the coordination of Ca2+ signaling across the glial population.

## Discussion

Our work reveals a bidirectional relationship between sleep and Ca2+ signaling in BBB glia during early life. While Ca2+ signaling in both SPG and PG contributes to sleep regulation in adult flies, larval sleep is particularly sensitive to disruption of ER Ca2+ signaling in SPG. The sleep-promoting effects of disrupting ER Ca2+ signaling occur without detectable changes in BBB permeability, pointing to a role for SPG in sleep regulation beyond their function as a diffusion barrier. Conversely, sleep deprivation during early life reduces intracellular Ca2+ levels in SPG and disrupts the temporal coordination of Ca2+ fluctuations among these cells. Together, these observations establish a role for BBB glia in the regulation of developmental sleep and identify glial Ca2+ dynamics as a cellular process sensitive to sleep loss during early life.

Although the contribution of glial Ca2+ signaling to sleep regulation has been studied primarily in adults, emerging evidence points to an important relationship between sleep and glia during nervous system development. Sleep loss during adolescence in mammals alters myelination and microglia-mediated synaptic pruning [30, 31], while developmental perturbations of oligodendroglial function have consequences for sleep regulation in adulthood [32]. Our findings demonstrate that glia themselves contribute to the regulation of sleep during early life. Moreover, while studies of glial Ca2+-dependent sleep regulation have focused largely on astrocytes and, more recently, ensheathing glia [9–11, 14, 16, 33], we identify Ca2+ signaling as a mechanism through which BBB glia regulate sleep and reveal developmental differences in the contribution of distinct glial populations to sleep regulation.

Previous studies have demonstrated that the neuronal mechanisms underlying sleep regulation change substantially across development [6, 34–37]. Such changes extend beyond neuronal circuits and are evident even within a single glial population: whereas perturbations of multiple components of the ER Ca2+ signaling machinery in SPG consistently promoted sleep in larvae, the effects of these manipulations were more varied in adults. Moreover, in adulthood, sleep was sensitive to perturbations of Ca2+ signaling in additional subcellular compartments of BBB glia, including the plasma membrane and mitochondria. Restricting knockdown of *Itpr* or *RyR* to adulthood was sufficient to increase sleep, demonstrating an ongoing role for ER Ca2+ signaling in SPG in adult sleep regulation. The emergence of Ca2+-dependent sleep regulation by PG in adulthood is particularly interesting given that PG, unlike SPG, continue to proliferate throughout larval development [22, 25]. The developmental changes in sleep regulation by BBB glia may thus reflect, in part, the maturation of the BBB itself. While increased BBB permeability has been associated with increased sleep in adult flies [20], BBB glial manipulations can also promote sleep without compromising barrier integrity [18]. Our findings in larvae similarly point to a role for SPG in sleep regulation beyond their function as a diffusion barrier. The mechanisms through which SPG influence sleep during early life may instead involve other aspects of BBB physiology, such as the regulation of molecular transport, cellular metabolism, or the release of signaling molecules that act on neuronal circuits.

A striking feature of our genetic screen was the sensitivity of larval sleep to perturbations of ER Ca2+ signaling in SPG. In non-excitable cells, Ca2+ signals frequently take the form of oscillations generated through repeated cycles of Ca2+ release from and reuptake into intracellular stores, with store-operated Ca2+ entry contributing to the maintenance of these oscillations [38–40]. The frequency, amplitude, and duration of Ca2+ oscillations can convey distinct information to downstream effectors, allowing Ca2+ to regulate diverse cellular processes. Notably, while reducing Ca2+ release from the ER through knockdown of *Itpr* or *RyR* increased larval sleep, manipulations predicted to increase cytosolic Ca2+ levels, such as *Serca* knockdown or Gq overexpression, also promoted sleep. Disruption of store-operated Ca2+ entry through knockdown of either *Stim* or *Orai* similarly increased larval sleep. A potential unifying feature of these manipulations is their capacity to disrupt physiological Ca2+ oscillations, either by impairing Ca2+ release, limiting the replenishment of ER Ca2+ stores, or altering the upstream regulation of Ca2+ release. The temporal properties of Ca2+ signaling in SPG, rather than simply the absolute levels of intracellular Ca2+, may therefore be particularly important for sleep regulation.

Beyond the temporal properties of Ca2+ signaling within individual cells, coordination of Ca2+ signals across populations of glial cells may be critical for their physiological functions. In the developing *Drosophila* CNS, coordinated Ca2+ oscillations among SPG cells depend on gap junction proteins and nutritional status and contribute to the regulation of neural stem cell reactivation [26]. However, genetic perturbation of either Innexin 1 or Innexin 2 in SPG did not alter larval sleep, raising the possibility that distinct properties of Ca2+ signaling in SPG underlie their roles in sleep regulation and neurogenesis. Our work identifies sleep loss as an additional physiological perturbation that disrupts coordinated Ca2+ signaling among SPG cells. The loss of intercellular coordination could not be fully accounted for by reduced fluctuation amplitude, highlighting the temporal organization of Ca2+ signaling across cells as a feature of glial physiology sensitive to sleep loss. A similar phenomenon has been described in the mammalian brain, where sleep deprivation reduces the synchrony of astrocytic Ca2+ signals during subsequent NREM sleep [10]. Intercellular Ca2+ coordination in glia may therefore be broadly sensitive to sleep loss. During early life, disruption of these dynamics may have consequences for nervous system development. We previously demonstrated that sleep deprivation during early larval development impairs neural stem cell proliferation [6], although the cellular mechanisms linking sleep and neurogenesis remain unknown. Given the established role of coordinated Ca2+ signaling in communication between BBB glia and neural stem cells, our findings point to a potential mechanism through which sleep loss influences neurogenesis. More broadly, our findings highlight the importance of non-neuronal cells as both regulators and targets of sleep during development.

## Materials and methods

### Fly stocks

The following lines have been maintained as laboratory stocks or were obtained from A. Sehgal: iso31, moody-gal4[23], NP6293-gal4[41], w1118; Tub-Gal80^ts^ (BL#7019) P{13xlexAop2:IVS: TdTomato-2A-GCamP6s}attp40[42] VDRC KK control (#60100), attP2 (BL#36306), attP40 (BL#36304) . Mdr65-gal4 (BL#50472) and Mdr65-LexA (BL#61562) were obtained from Bloomington Drosophila Stock Center at Indiana University, Bloomington, USA (BL). UAS-RNAi lines were obtained from (BL) and the Vienna Drosophila RNAi Center, Vienna, Austria (VDRC). The lines used and their sources are indicated below; the lines used for the results reported here are indicated in bold: for IP3R (Inositol 1,4,5, -tris-phosphate receptor; CG1063): **BL#25937**, VDRC#6486; cacophony (Ca^2+^-channel protein α1 subunit A; CG1522): **BL#27244**, VDRC#104168; Ca^2+^ α1D (Ca^2+^-channel protein α1 subunit D; CG4894): BL#25830; **VDRC#51491**; Ca^2+^ α1T (Ca^2+^-channel protein α1 subunit T; CG15899): BL#26251; **VDRC#108827**; SERCA (sarco-endoplasmic reticulum calcium ATPase; CG3725): **VDRC#4474**, VDRC#107446, BL#25928; Orai (CG11430) **BL#53333**, VDRC#12221, dSTIM (Stromal interaction molecule, CG9126): BL#51685; **VDRC#106256**; RyR (Ryanodine receptor, CG10844): **BL#29445**; VDRC109631; Inx1 (Innexin 1, optic ganglion reduced, ogre, CG3039): **BL#27283**; MCU (Mitochondrial calcium uniporter, CG18769): **BL#42580**, VDRC#9501; Letm1 (Leucine zipper and EF-hand containing transmembrane protein 1, CG4589): BL#37502; MICU1 (Mitochondrial Ca^2+^ uptake 1, CG4495): BL#41909.

### Larval rearing and sleep assays

Adult flies were raised and maintained on standard molasses food (8.0% molasses, 0.55% agar, 0.2% Tegosept, and 0.5% propionic acid) at 25 °C on a 12 h:12 h light:dark (LD) cycle. To collect synchronized L2 larvae, adult flies were placed in an embryo collection cage (Genesee Scientific, catalog no. 59-100) and eggs were laid on a petri dish containing 3% agar, 2% sucrose, and 2.5% apple juice with yeast paste on top. Animals developed on this media for 2 days. Sleep assays for L2 larvae were performed using the LarvaLodge and image acquisition parameters as described previously [6, 43]. Briefly, molting L2 larvae were placed into individual wells of the LarvaLodge containing 120 μl of 3% agar and 2% sucrose media covered with a thin layer of yeast paste. The LarvaLodge was covered with a transparent acrylic sheet and placed into a DigiTherm (Tritech Research) incubator at 25°C for imaging. Experiments were performed in the dark.

### Adult fly sleep assays

Adult female flies were collected 2–3 d after eclosion and aged to 5–7 d in group housing at 25 °C on a 12 h:12 h light:dark schedule, unless otherwise noted. Female flies were housed with males to ensure mated status upon loading. Flies were then anesthetized on CO2 pads (Genesee Scientific, #59-114) and loaded into individual glass tubes supplied (with 5% sucrose, 2% agar food) for monitoring locomotor activity in MultiBeam Activity Monitors (Trikinetics, Waltham, MA). Flies were monitored for at least 2 d. Activity was measured in 1 min bins and sleep was defined as 5 min of inactivity. Activity indices were measured as number of beam breaks per minute of waking activity. Data were analyzed using Rethomics. For comparisons involving RNAi genotypes, sleep parameters were normalized to the average of the two corresponding parental controls: the driver-only control (*moody-*GAL4 or *NP6293-*GAL4) and the UAS-RNAi-only control. The average value of these two controls was set to 100%, and the values for each RNAi genotype were expressed as a percentage of this reference.

For temporal knockdown experiments using the TARGET system [44], parental crosses expressing moody-GAL4;tub-Gal80^ts^ or the indicated RNAi were raised at 18 °C. Immediately upon eclosion, female flies were collected and moved to 29 °C for 5 days. Sleep assays were conducted at 29°C.

### Larval Sleep Deprivation

Larval sleep deprivation was performed following a previously described protocol [6] with modifications. Briefly, after a 1-h habituation period in the LarvaLodge, larvae were exposed to high-intensity blue light stimulation (1 A; 39.8 µW/mm^2^) for 30 s every 2 min over a 4-h period. Undisturbed control animals were maintained in a separate incubator for the same duration without light stimulation. To establish a criterion for successful sleep deprivation, total sleep was assessed individually for each larva and compared with the mean total sleep of the undisturbed control group. Larvae exhibiting total sleep equal to or below 80% of the control group mean were classified as sleep-deprived and included in subsequent analyses. Larvae that did not meet this criterion were excluded from subsequent analyses, accounting for less than 10% of the total larval population. For comparisons involving RNAi genotypes, the same normalization procedure described above for adult flies was applied to larval sleep data.

### Dye penetration assay and quantification

Larvae were dissected at the tail and inverted to expose the brain. The tissue was incubated for 30 min at room temperature in hemolymph like medium with 20 µg/ml tetramethylrhodamine-conjugated, lysine-fixable dextran (10,000 MW; Fluoro-Ruby; ThermoFisher, D1817). The tissue was then rinsed with 1 x PBS and fixed in 4% paraformaldehyde for 15 min at room temperature. Following fixation, samples were washed three times for 10 min each in PBS, transferred to a 50:50 mixture of PBST and glycerol for 20 minutes, and mounted in VECTASHIELD (Vector Laboratories). Brains were imaged using a Leica SP8 confocal microscope. Dextran penetration was quantified in Fiji by measuring the mean pixel intensity within representative regions of interest (ROIs) in the brain lobes and ventral nerve cord. Fluorescence intensity values were normalized to the mean value of the control group.

### Ca^2+^ imaging

*Ex vivo Ca²⁺ imaging*. Brains were dissected and mounted in artificial hemolymph (AHL) buffer consisting of (in mM): 108 NaCl, 5 KCl, 2 CaCl2, 8.2 MgCl2, 4 NaHCO3, 1 NaH2PO4-H2O, 5 trehalose, 10 sucrose, 5 HEPES (pH 7.5). Brains were mounted on poly-l-lysine slides using imaging spacers (Grace Bio-Labs, ref#654008) and covered with a coverslip. Images were acquired using a Leica SP6 laser-scanning confocal microscope equipped with a 40× water immersion objective at a resolution of 512 × 512 pixels with bidirectional scanning. Z-stacks were acquired at 0.5 µm intervals to encompass the surface SPG cells of the brain lobe. Excitation was performed using 488-nm and 555-nm laser lines.

*In vivo Ca²⁺ imaging*. Larvae were immobilized using low-melting-point agarose following a previously described embedding protocol [45] with modifications. Briefly, larvae were embedded in 10 µL of 1% low-melting-point agarose on poly-l-lysine coated slides fitted with imaging spacers and covered with a coverslip. Immobilized larvae were imaged using an Ultima Investigator Plus laser-scanning microscope (Bruker) equipped with an UMPlanFI 20×/1.0 WD water-immersion objective. GCaMP6s and TdTomato fluorescence were simultaneously excited using a 920-nm two-photon laser and collected through green (ET525/70m-2P) and red (ET595/50m-2P) emission filters, respectively, using a 700SP dichroic mirror in the detection path. Image acquisition was controlled using Prairie View 5.8 software at a resolution of 512 × 512 pixels. Time-lapse imaging was performed by repeatedly acquiring a single optical section over a 10-min recording period, with each acquisition cycle lasting approximately 3 s. A total of 144 acquisition cycles were collected using resonant galvo scanning. Ca2+ signals were monitored using GCaMP6s, with TdTomato serving as a reference fluorophore. Single optical sections were selected to include the largest possible number of surface SPG cells that could be simultaneously visualized across the brain lobes and VNC. For sleep-deprived larvae, imaging was performed within 10 min following the end of sleep deprivation to minimize potential variability associated with post-deprivation cellular response.

### Ca^2+^ Imaging analysis

*Ex vivo:* Image processing and measurement of fluorescence intensity were performed in ImageJ. Regions of interest (ROIs) were manually drawn to encompass individual tdTomato-positive SPG cells and mean fluorescence intensities were measured for each ROI. A 3×3 smoothing filter in ImageJ was applied to the GCaMP6s and TdTomato channels before calculating the background-subtracted mean intensity of each cell body. The ratio of mean GCaMP/TdTomato intensities was calculated for 3-4 SPG nuclei on the surface of brain lobes per animal. All analysis was done blind to experimental conditions.

*In vivo:* Image processing and fluorescence intensity measurements were performed using Fiji, following a previously described protocol for live imaging of larval SPG cells[26], with modifications. Briefly, ROIs were manually selected in the first frame of each recording and tracked throughout the movie. Tracking was performed using the relatively stable red channel (TdTomato). ROI tracking was performed using a Fiji script based on image correlation between consecutive frames. Briefly, the script calculates the correlation between the tracking window in consecutive frames, and the position of the correlation peak is used to determine the displacement required to maintain the ROI centered on the same cellular region. Mean fluorescence intensity was measured for each ROI in both channels, and the GCaMP6s/TdTomato fluorescence ratio was calculated for each time point.

### Cross-correlation analysis

Cross-correlation analysis was performed in Prism (GraphPad Software) to assess the temporal coordination of Ca^2+^-related signals between SPG cells in the brain lobes and VNC. For each ROI, the fluorescence ratio time series was detrended by subtracting a centered 35-frame moving average from the original signal to remove slow baseline fluctuations. The resulting detrended signals were then Z-score normalized. Pairwise Pearson cross-correlations were calculated for all ROI pairs within the VNC and brain lobes separately, without comparing ROIs across regions. For each region, three pairwise comparisons were performed. Correlation coefficients were calculated across temporal shifts (lags) ranging from −7 to +7 frames. A peak correlation at zero lag indicates maximal temporal association without a detectable time shift, whereas a peak at a non-zero lag indicates a temporal offset between the signals. Correlation coefficients at zero lag were Fisher z-transformed before averaging across ROI pairs for each animal. Animal-level mean Fisher z-transformed correlation coefficients were used for comparisons between experimental conditions.

### Fluctuation amplitude analysis

To quantify the magnitude of Ca^2+^-related signal fluctuations, the standard deviation of the detrended GCaMP6s/TdTomato fluorescence ratio was calculated separately for each ROI. The detrended signal was obtained by subtracting a centered 35-frame moving average from the original fluorescence ratio time series. Standard deviation values were calculated over the same temporal interval for all ROIs. For each animal, values from individual ROIs were averaged separately for the VNC and brain lobes, and these animal-level means were used for comparisons between experimental conditions.

### Statistical Analysis

All statistical analyses were performed using GraphPad Prism (GraphPad Software). Normality was assessed using the Shapiro–Wilk test, and homogeneity of variances was evaluated using an appropriate test for each analysis. These assessments were used to determine the use of parametric or non-parametric statistical tests. For comparisons between two conditions, unpaired two-tailed Student’s t-tests or Mann–Whitney U tests were used, as appropriate. For comparisons among multiple groups, ordinary one-way analysis of variance (ANOVA) followed by Tukey’s multiple-comparisons test or the Kruskal–Wallis test followed by Dunn’s multiple-comparisons test was used, as appropriate. Each experiment included at least three independent biological replicates. Samples were grouped according to genotype or experimental manipulation, and statistical analyses were performed on the aggregated data. No outliers were excluded from the analyses.

## Acknowledgments

We thank members of the Kayser Lab and Penn Chronobiology Sleep Institute for helpful discussions and input.

## Author contributions

Conceptualization: JCL, MSK

Investigation: JCL, VY

Writing – Original Draft: JCL, MSK

Writing – Review and Editing: All authors

Project Supervision and Funding: MSK

---

**Table S1.** Effects of manipulating Ca²⁺ signaling in SPG cells on larval sleep.

| **Genotype (moody>)** | **Subcellular localization/Function** | **Total sleep (% control)** | **Bout number (% control)** | **Bout Length (% control)** | **Waking activity (% control)** |
|---|---|---|---|---|---|
| ItpR-RNAi | ER | 129*** | 79** | 154**** | 84 |
| RyR-RNAi | ER | 134**** | 82** | 169**** | 93 |
| Orai-RNAi | ER | 126** | 93 | 148** | 86 |
| Stim-RNAi | ER | 127** | 94 | 141** | 87 |
| Serca-RNAi | ER | 114* | 96 | 130** | 90 |
| Ca<sup>2+</sup>α1D-RNAi | Plasma membrane | 112** | 85* | 126** | 84 |
| Ca<sup>2+</sup>α1T-RNAi | Plasma membrane | 86 | 101 | 85 | 94 |
| cacophony-RNAi | Plasma membrane | 102 | 94 | 100 | 101 |
| MCU-RNAi | mitochondria | 100 | 88 | 114 | 107 |
| Micu1-RNAi | mitochondria | 103 | 101 | 97 | 103 |
| Letm1-RNAi | mitochondria | 98 | 93 | 109 | 104 |
| INX1-DN | intercellular communication | 92 | 93 | 97 | 105 |
| INX2-DN | intercellular communication | 106 | 90 | 119 | 124* |
| UAS-Gq | Ca<sup>2+</sup>signaling | 114* | 82* | 139*** | 104 |
| CanB-RNAi | Ca<sup>2+</sup>signaling | 117* | 97 | 134* | 72* |
| UAS-PV-MYC | Ca<sup>2+</sup>signaling | 108 | 108 | 101 | 90 |

Values are expressed as percentages relative to the average of the two parental controls (set to 100%). Statistical analyses were performed using one-way ANOVA or the Kruskal–Wallis test, as appropriate based on normality assessment, followed by the corresponding multiple-comparison test. \*p < 0.05, \*\*p < 0.01, \*\*\*p < 0.001, \*\*\*\*p < 0.0001.

**Figure S1.**
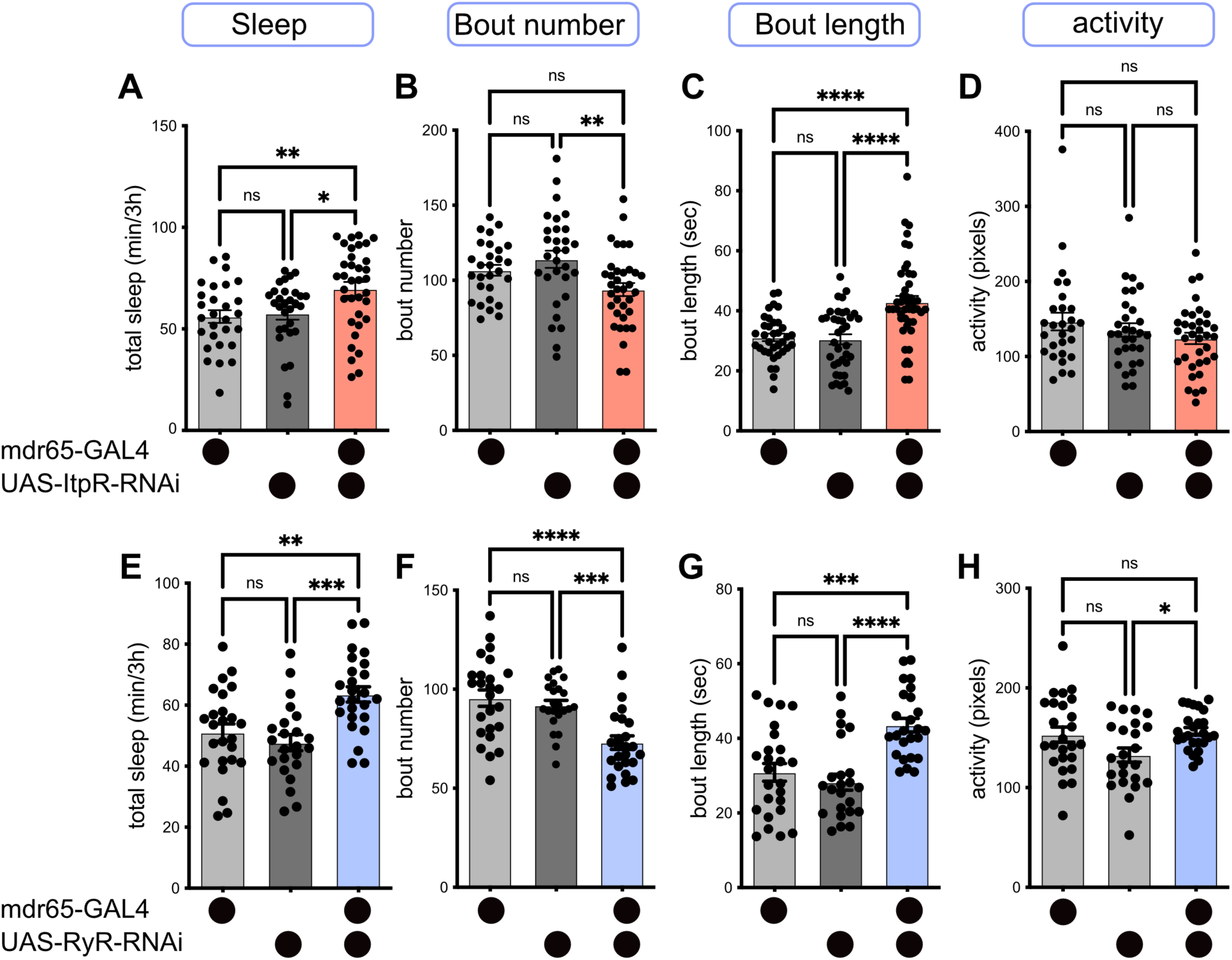
Knockdown of ER Ca^2+^ channels in SPG cells using an independent driver recapitulates the increased larval sleep phenotype. Quantification of sleep amount, bout number, bout length, and waking activity in L2 larvae expressing RNAi targeting *Itpr* (A-D) or *RyR* (E-H) under the control of the subperineurial glia driver (*mdr65*-Gal4), compared with their respective genetic controls. n = 23-25 larvae per genotype. Statistical comparisons were performed using ANOVA followed by Tukey’s multiple-comparisons test (A–F, H) or the Kruskal–Wallis test followed by Dunn’s multiple-comparisons test (G), as appropriate based on normality assessment. ns, not significant; *p* < 0.05, **p < 0.01, ***p < 0.001, ****p< 0.0001.

**Figure S2.**
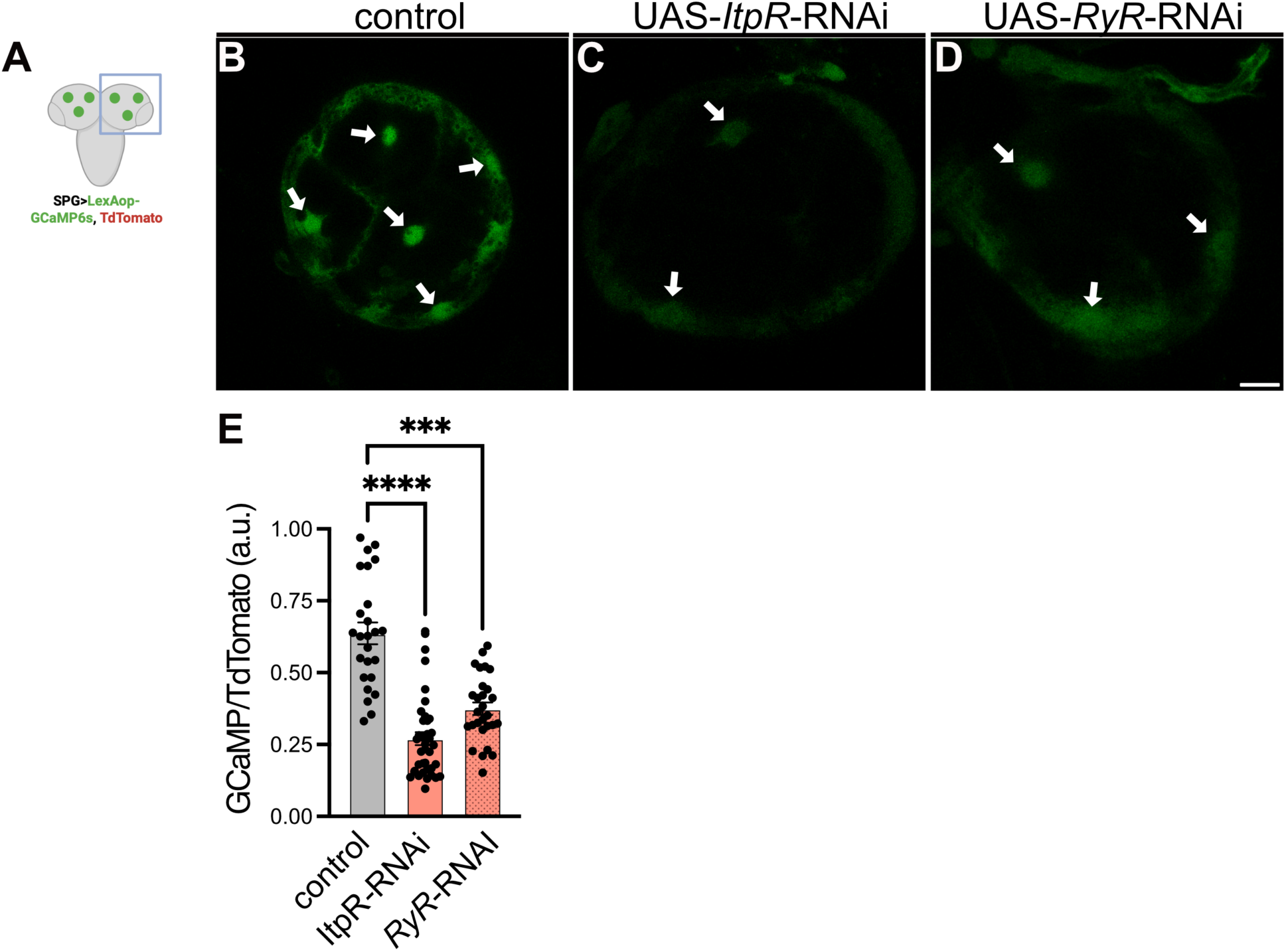
Knockdown of *Itpr* or *RyR* in SPG cells reduces intracellular Ca^2+^ levels. **(A)**. Schematic representation of a larval brain expressing GCaMP6s and TdTomato in SPG cells (moody-gal4 and mdr65-LexA driver). The box indicates the brain lobe shown in panels B-D. *Ex vivo* imaging of SPG cells in L2 control (**B**) or larvae expressing RNAi against *ItpR* (**C**) or *RyR* (**D**). Arrows indicate SPG nuclei. Scale bar: 20 µm. Quantification of the GCaMP6s/TdTomato fluorescence ratio per cell (**E**). n = 30 cells (control), 39 cells (*ItpR* RNAi), and 28 cells (*RyR* RNAi) from 9, 15, and 12 larvae, respectively. Statistical significance was assessed using the Mann–Whitney U test. ***p< 0.001, ****p < 0.0001.

**Figure S3.**
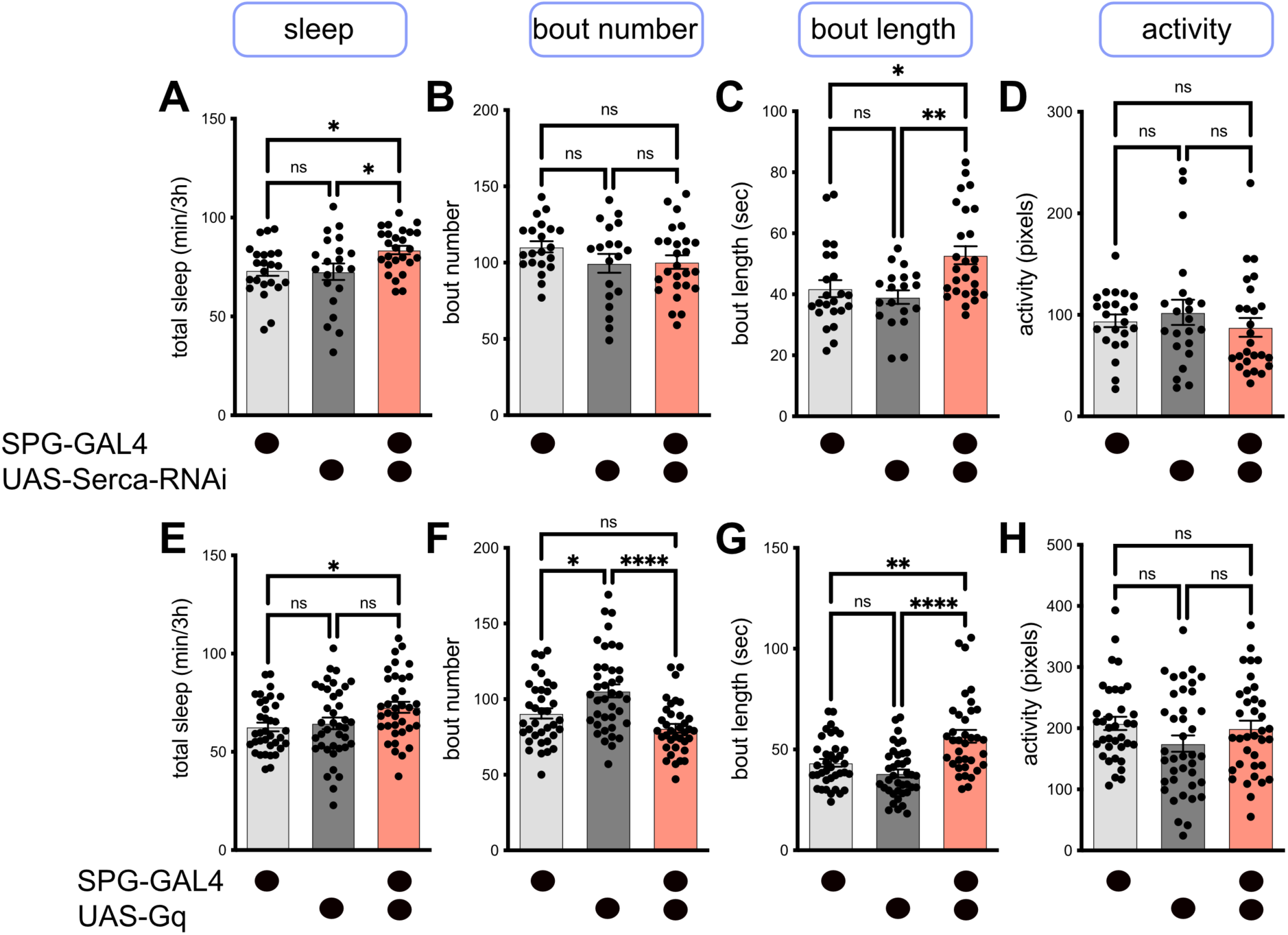
Knockdown of *Serca* or overexpression of Gq in SPG cells increases larval sleep. Quantification of sleep amount, bout number, bout length, and waking activity in L2 expressing RNAi targeting *Serca* (A-D) or UAS-*Gq* (E-H) under the control of the subperineurial glia driver (*moody*-Gal4), compared with their respective genetic controls. n = 20-35 larvae per genotype. Statistical comparisons were performed using ANOVA followed by Tukey’s multiple comparison tests (A-C, E,F and H) or Kruskal-Wallis followed by Dunn’s comparison test (D, G); ns: not significant; *p < 0.05, **p < 0.01, and ****p < 0.0001.

**Figure S4.**
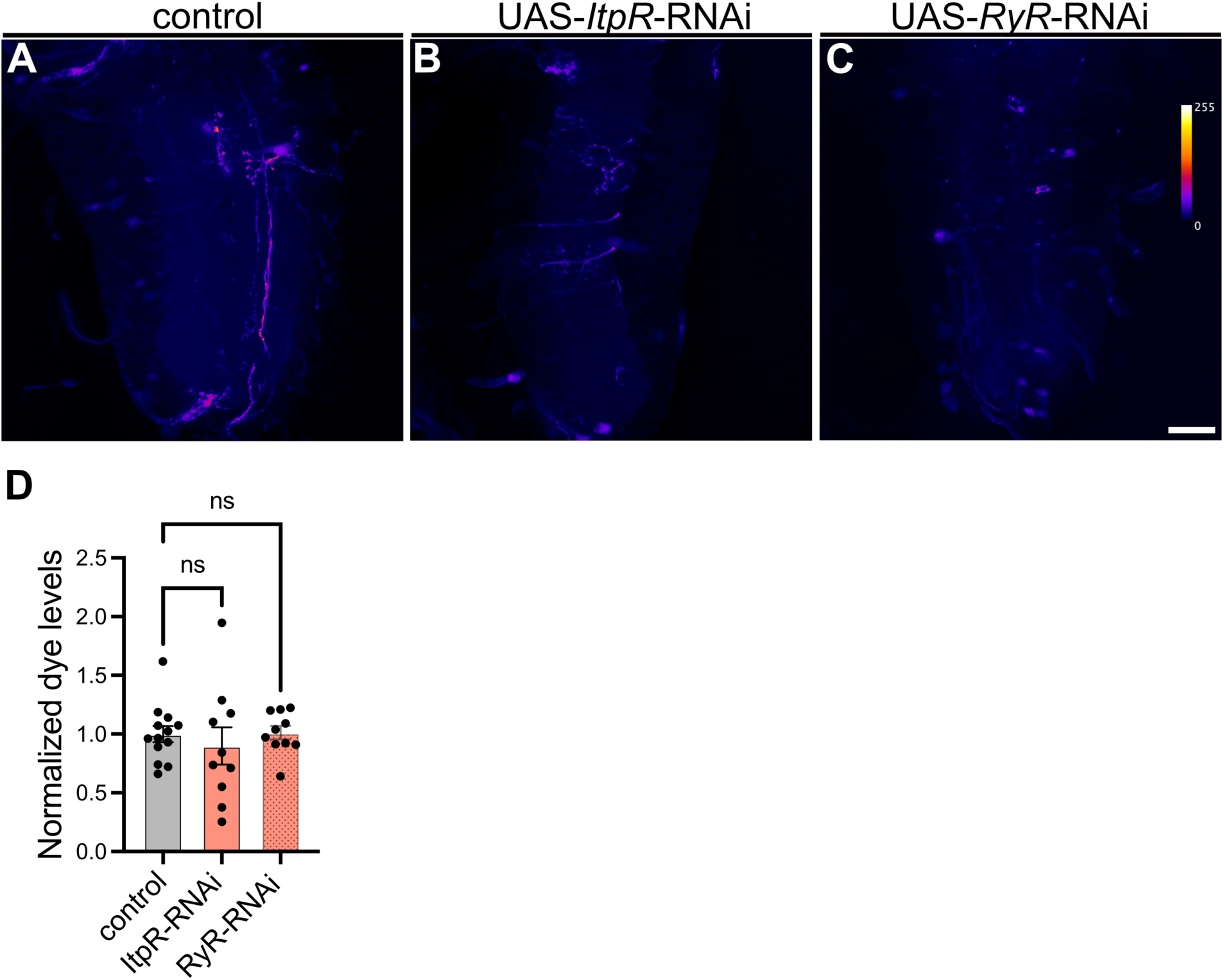
Knockdown of *ItpR* or *RyR* in SPG cells does not alter BBB permeability. Ventral nerve cords (VNCs) from L2 (**A**) or larvae expressing *ItpR*-RNAi (**B**) or *RyR*-RNAi (**C**) under the control of *moody*-GAL4 were stained with 10-kDa rhodamine-dextran. Scale bar= 10 µm. (**D**) Quantification of dextran penetration into the CNS in control, *ItpR*-RNAi, and RyR-RNAi larvae. Dextran levels were normalized to the control group. N = 10–13 larvae per genotype. Statistical comparisons were performed using Kruskal–Wallis test followed by Dunn’s multiple-comparisons test.

**Table S2.** Effects of manipulating Ca²⁺ signaling in SPG cells on adult fly sleep.

| **Genotype (moody>)** | **Subcellular localization/Function** | **Day/Night** | **Total sleep (% control)** | **Bout number (% control)** | **Bout Length (% control)** | **activity (% control)** |
|---|---|---|---|---|---|---|
| ItpR-RNAi | ER | Day | 100 | 101 | 99 | 97 |
|  |  | Night | 116** | 100 | 123* | 87 |
| RyR-RNAi | ER | Day | 125*** | 108 | 123** | 94 |
|  |  | Night | 124*** | 92 | 139**** | 102 |
| Orai-RNAi | ER | Day | 121** | 87 | 152*** | 90 |
|  |  | Night | 94 | 87 | 101 | 89 |
| Stim-RNAi | ER | Day | 86** | 177**** | 47**** | 50*** |
|  |  | Night | 83** | 180**** | 59*** | 62*** |
| Serca-RNAi | ER |  |  | Lethal |  |  |
| Ca<sup>2+</sup>α1D-RNAi | Plasma membrane | Day | 102 | 100 | 101 | 109 |
|  |  | Night | 108 | 100 | 110 | 111 |
| Ca<sup>2+</sup>α1T-RNAi | Plasma membrane | Day | 126*** | 126*** | 101 | 95 |
|  |  | Night | 115** | 97 | 119* | 96 |
| cacophony-RNAi | Plasma membrane | Day | 97 | 88 | 112 | 92 |
|  |  | Night | 110* | 116* | 103 | 91 |
| MCU-RNAi | mitochondria | Day |  | Lethal |  |  |
|  |  | Night |  |  |  |  |
| Micu1-RNAi | mitochondria | Day | 100 | 101 | 98 | 96 |
|  |  | Night | 102 | 98 | 104 | 96 |
| Letm1-RNAi | mitochondria |  |  | Lethal |  |  |
| INX1-DN | intercellular communication | Day | 91 | 101 | 96 | 73** |
|  |  | Night | 93 | 118** | 101 | 89* |
| INX2-DN | intercellular communication | Day | 97 | 105 | 91 | 99 |
|  |  | Night | 106 | 90 | 119 | 124 |
| UAS-Gq | Ca<sup>2+</sup> signaling | Day |  | ND |  |  |
|  |  | Night |  | ND |  |  |
| UAS-PV-MYC | Ca<sup>2+</sup> signaling | Day | 102 | 104 | 98 | 97 |
|  |  | Night | 100 | 96 | 104 | 99 |
| CanB-RNAi | Ca2+ signaling | Day | 106 | 119* | 88 | 92 |
|  |  | Night | 122*** | 103 | 121** | 92 |

Values are expressed as percentages relative to the average of the two parental controls (set to 100%). Statistical analyses were performed using one-way ANOVA or the Kruskal–Wallis test, as appropriate based on normality assessment, followed by the corresponding multiple-comparison test. \*p<0.05 \*\* p<0.01 \*\*\* p<0.001 \*\*\*\*p<0.0001

**Table S3.** Effects of manipulating Ca²⁺ signaling in PG cells on larval sleep.

| **Genotype (NP6293>)** | **Subcellular localization/Function** | **Total sleep (% control)** | **Bout number (% control)** | **Bout Length (% control)** | **Waking activity (% control)** |
|---|---|---|---|---|---|
| ItpR-RNAi | ER | 126<sup>a</sup> | 107 | 120 | 78 |
| RyR-RNAi | ER | 111 | 121<sup>a</sup> | 97 | 126<sup>a</sup> |
| Orai-RNAi | ER | 97 | 104 | 93 | 105 |
| Stim-RNAi | ER | 105 | 100 | 114 | 92 |
| Serca-RNAi | ER | 100 | 75 | 94 | 90 |
| Ca<sup>2+</sup>α1D-RNAi | Plasma membrane | 107 | 124<sup>a</sup> | 88 | 72 |
| Ca<sup>2+</sup>α1T-RNAi | Plasma membrane | 109 | 115 | 92 | 93 |
| cacophony-RNAi | Plasma membrane | 126 | 103 | 122<sup>a</sup> | 87 |
| MCU-RNAi | mitochondria | 100 | 99 | 95 | 112 |
| Micu1-RNAi | mitochondria | 98 | 105 | 96 | 100 |
| Letm1-RNAi | mitochondria | 88 | 92 | 148** | 136** |
| INX1-DN | intercellular communication | 97 | 102 | 98 | 107 |
| INX2-DN | intercellular communication | 83 | 90 | 95 | 183**** |
| UAS-Gq | Ca<sup>2+</sup>signaling | 128* | 79* | 164**** | 144*** |
| CanB-RNAi | Ca<sup>2+</sup>signaling | 85 | 86 | 104 | 96 |
| UAS-PV-MYC | Ca<sup>2+</sup>-signaling | 102 | 99 | 103 | 96 |

Values are expressed as percentages relative to the average of the two parental controls (set to 100%). Statistical analyses were performed using one-way ANOVA or the Kruskal–Wallis test, as appropriate based on normality assessment, followed by the corresponding multiple-comparison test. \*p<0.05\*\*p<0.01 \*\*\*p<0.001 \*\*\*\* p<0.0001 <sup>a</sup>=significant difference with one control.

**Table S4.**
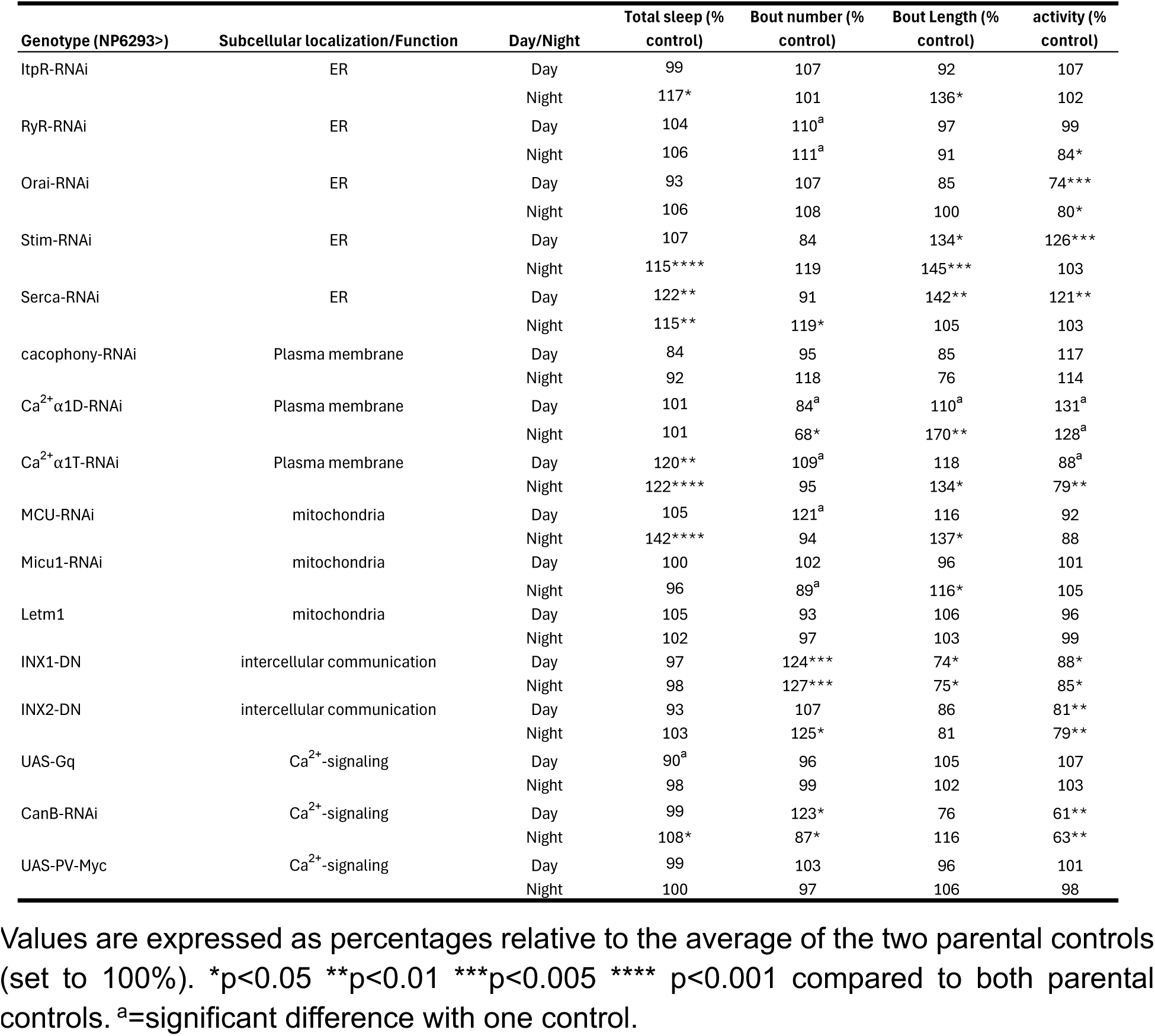
Effects of manipulating Ca²⁺ signaling in PG cells on adult fly sleep.

**Figure S5.**
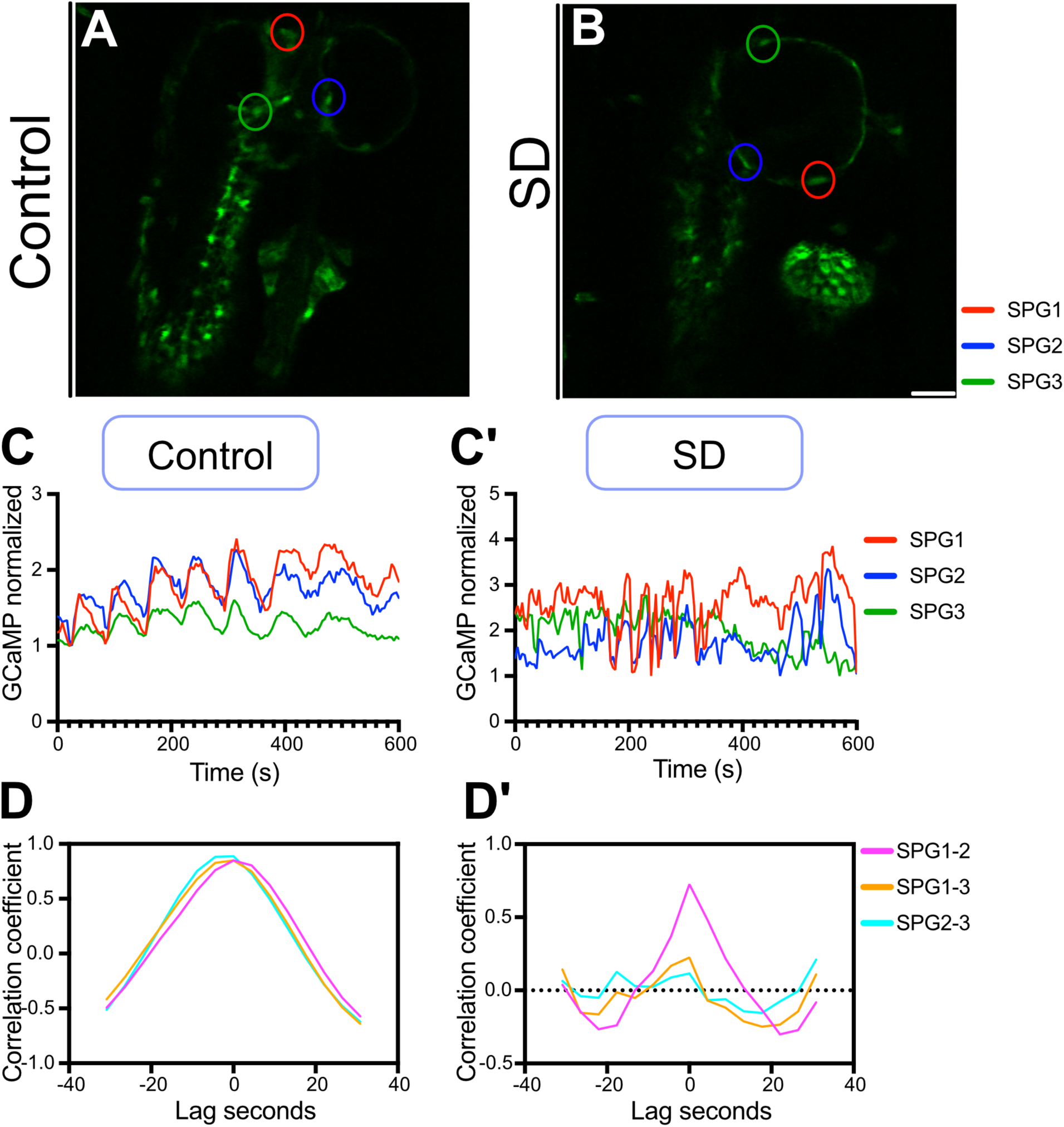
Larval SD disrupts the temporal coordination of Ca^2+^ signals among SPG cells in the brain lobes *in vivo*. (**A-B**) Representative images of SPG cells in control (**A**) and sleep-deprived (**B**) larvae. Circles indicate three SPG cells in the brain lobes selected for analysis. Cells with clearly identifiable nuclei were selected for imaging analysis. Scale bar: 50 µm. (**C-C’**) Representative time series showing normalized GCaMP6s/TdTomato fluorescence ratios from the three SPG cells indicated in (A-B), recorded over 10 min in control and SD larvae. Fluorescence ratios were normalized to the minimum value of each region of interest. (**D-D’**) Representative pairwise cross-correlation curves from the brain lobes recordings shown in (C). Cross-correlations were calculated for all three possible pairs of SPG cells across temporal shifts (lags) ranging from -7 to +7 frames (approximately −31 to +31 s).

**Figure S6.**
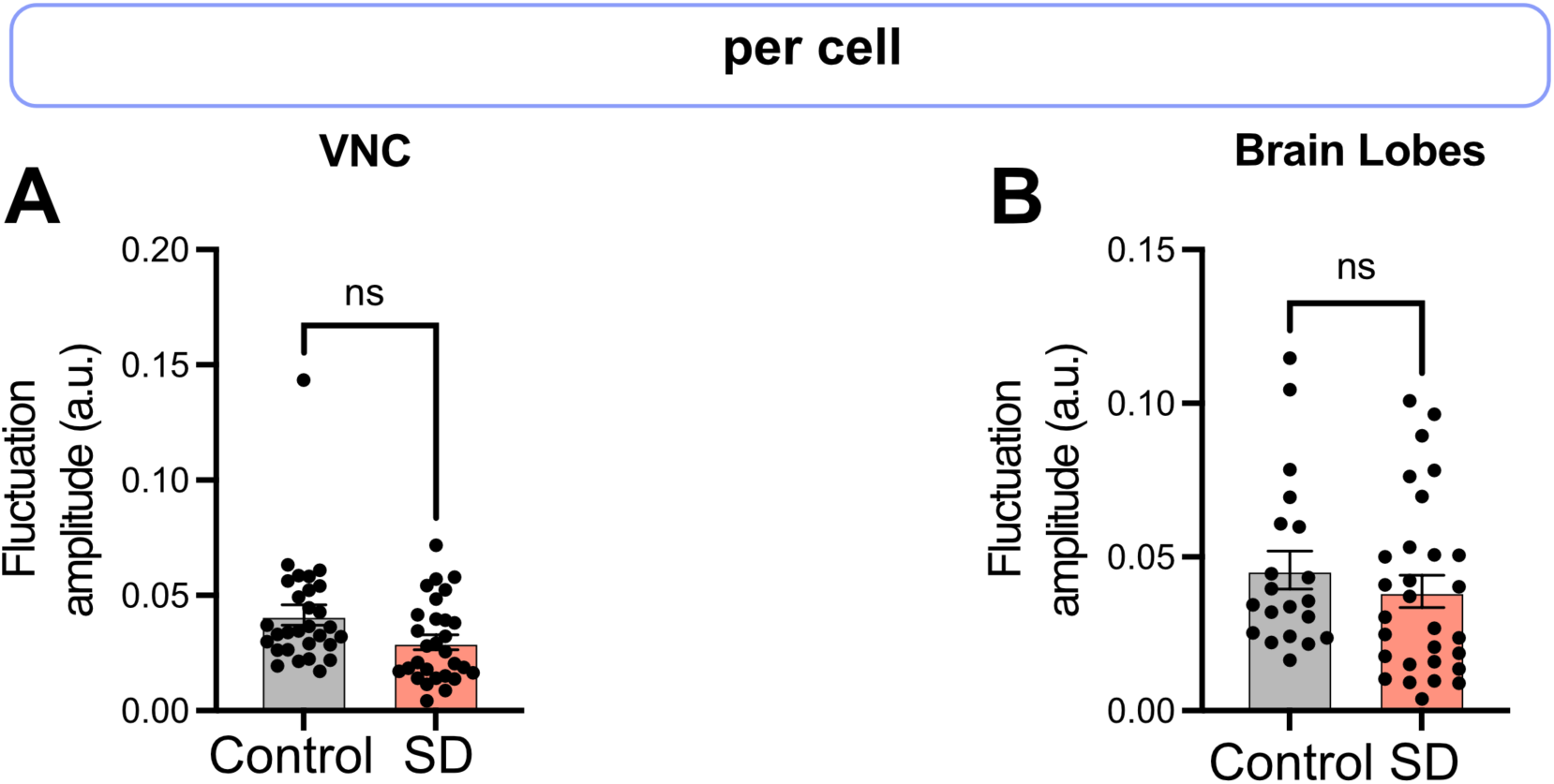
Sleep deprivation does not significantly alter fluctuation amplitude in SPG cells at the cellular level. Fluctuation amplitude was quantified as the standard deviation of the detrended GCaMP6s/TdTomato fluorescence ratio for individual SPG cells in control and sleep-deprived (SD) larvae. (**A–B**) Cell-level analysis of fluctuation amplitude in the VNC and brain lobes. Each dot represents an individual ROI. Bars represent mean ± SEM. n = 30 cells (control and SD) from 10 larvae per condition. Nested t-test. *p*< 0.05; ns, not significant.

